# All-optical physiology identifies inhibitory synaptic plasticity that gates rapid place field formation

**DOI:** 10.64898/2026.12.23.776555

**Authors:** Kohleman Swift, Xingyu Chen, Kailong Wen, Roshni Parulekar-Martins, Sehoon Kang, Caitlin Lienkaemper, Erin Wong, Adrienne Kashay, Kevin Chen, Ila Fiete, Linlin Z. Fan

**Author notes:** These authors contributed equally to this work (Kohleman Swift, Xingyu Chen).

## Abstract

Learning and memory have been associated with changes in excitatory synaptic strength, but whether and how inhibitory synaptic plasticity contributes to rapid information encoding in behaving mammals remains unclear. We combined genetically encoded voltage imaging with targeted optogenetic activation of presynaptic inhibitory neurons and postsynaptic pyramidal neurons to resolve inhibitory synaptic plasticity in behaving mice. Targeted optogenetic activation of individual CA1 pyramidal cells suppressed inhibitory synaptic transmission from cholecystokinin-expressing basket cells (CCKBCs). This suppression was specific to the activated pyramidal cell, was mediated by endocannabinoids, and operated on a seconds-long timescale. Optogenetic activation of CCKBCs truncated plateau potentials and impaired rapid place field formation. Furthermore, this endocannabinoid-mediated plasticity was required for robust rapid place field formation. In a computational model, it enhanced and accelerated synaptic potentiation. These results reveal an inhibitory synaptic mechanism gating behavioral timescale plasticity and establish an all-optical methodology to resolve inhibitory synaptic plasticity in behaving mammals.

## Introduction

Learning and memory involve plastic changes in synaptic strength and circuit dynamics^1,2^, yet in behaving mammals little is known about which synapses between which neurons are modified, when these modifications occur to enable memory formation, or what signals between these neurons alter synaptic efficacy. Excitatory synaptic plasticity is thought to underlie learning and memory^3–11^, whereas inhibition is thought to gate that plasticity^12,13^ and modulate response gain^14^. Such gating can arise from changes in interneuron activity^13,15^. Yet inhibitory synapses are themselves plastic: diverse forms of inhibitory synaptic plasticity exist^16–21^, and inhibitory synapses undergo structural remodeling in vivo^22–24^. However, whether and how plasticity at identified inhibitory synapses contributes to rapid learning in behaving mammals remains largely unclear.

The hippocampus is crucial for spatial learning and contextual memory^25–30^. Whole-cell electrophysiology of single hippocampal CA1 pyramidal cells (PYRs)^31–33^ during rodent spatial navigation identified behavioral timescale synaptic plasticity (BTSP)^31^. BTSP is induced by plateau potentials, enables rapid place field formation, and operates on behaviorally relevant, seconds-long timescales. All-optical measurements further demonstrated potentiation of CA2/3 inputs onto individual CA1 pyramidal cells during place field induction^34,35^.

The emergence of hippocampal place fields involves multiple mechanisms. Increased excitability or disinhibition could unmask pre-existing spatially tuned excitatory inputs^36–38^. Excitatory synaptic plasticity within and across hippocampal regions^31,34,35,39^ could further shape the properties of existing place fields or drive the formation of new ones. Electrophysiological, optogenetic, and genetic studies have revealed that diverse inhibitory neurons shape hippocampal spatial representations^40–49^. However, since interneuron activity rather than synaptic transmission was monitored or manipulated *in vivo*, it remains unknown whether inhibition is itself modified during rapid place field formation and, if so, where the change occurs. One view is that interneuron activity changes^48,50^, providing competitive gain control over many pyramidal cells to select which cells are active^36^. Yet such change occurs only hours after place field emergence^48^ or accompanies place fields that are not specific to the optogenetic stimulation location^36,50^. Alternatively, inhibitory synapses themselves may change, providing cell-specific synaptic control of place field formation: *ex vivo* studies have shown bidirectional inhibitory synaptic plasticity in *Fos*-activated CA1 pyramidal cells^51^, and computational work suggests a role for such plasticity in learning^52,53^. Such plasticity could selectively regulate inhibition onto individual pyramidal cells and shape their spatial tuning^54^.

One candidate form of inhibitory synaptic plasticity is endocannabinoid (eCB)-mediated depolarization-induced suppression of inhibition (DSI). Strong postsynaptic depolarization can transiently suppress inhibitory synaptic inputs^55,56^ through retrograde eCB signaling^18,20,57^. In hippocampal CA1, perisomatically projecting cholecystokinin-expressing basket cells (CCKBCs) express the highest levels of the cannabinoid type 1 receptor (CB_1_) at their axon terminals^58–61^, and disrupting their connectivity impairs spatial information coding in CA1^49^. In contrast, parvalbumin-expressing basket cells (PVBCs) and somatostatin-expressing interneurons exhibit little or no CB_1_ expression in CA1^61,62^. Recent work has demonstrated eCB signaling in vivo and DSI-like mechanisms correlated with spontaneous plateau-driven complex spikes^63^. Studies in other brain regions have implicated eCB-mediated suppression of inhibition in threat memory generalization^64^ and learned suppression of innate fear responses^65^, and eCB-mediated excitatory synaptic potentiation in one-shot learning^66^. These observations raise the possibility that plateau activity recruits inhibitory synaptic plasticity that, in turn, regulates rapid place field formation. However, whether plateau potentials causally induce this suppression, on what timescale it operates, whether it is specific to the active cell, and whether this feedback regulates the induction of BTSP and enables rapid place field formation in behaving mammals remain unknown.

Addressing these questions would require measuring and manipulating inhibitory synaptic transmission and plasticity while recording and controlling pyramidal cell activity and place field induction during behavior. These remain challenging due to the difficulty of performing simultaneous manipulation and recording of pre- and postsynaptic cells^67,68^. Extracellular recordings^43,69,70^ and Ca^2+^ imaging cannot resolve inhibitory synaptic potentials and thus cannot localize or quantify inhibitory synaptic plasticity between identified cells. Recent advances in all-optical physiology—simultaneous patterned optogenetic stimulation and genetically targeted voltage imaging^71–75^—allowed optical probing of synaptic function between identified cells with millisecond resolution and millivolt sensitivity in behaving mammals^34,63^, making it possible to directly and causally address how neuronal activity induces inhibitory synaptic plasticity and how this plasticity regulates plateau potentials and rapid place field formation.

Here, we combined voltage imaging with center-surround optogenetic stimulation to characterize CCKBC activity and to measure CCKBC-to-PYR inhibitory transmission in mice navigating a virtual-reality environment. All-optical induction and recording revealed that plateau potentials causally induced a suppression of inhibition that was specific to the cell that generated the plateau potential, required eCB signaling, and operated on a seconds-long timescale. Optogenetic activation of CCKBCs truncated plateau potentials and impaired rapid place field formation, and CB_1_ blockade impaired place field formation as well. Incorporating eCB-mediated suppression of inhibition into a computational BTSP model enhanced synaptic potentiation and increased the learning rate. These findings identify an inhibitory synaptic feedback mechanism that gates rapid hippocampal plasticity, and establish an all-optical approach for measuring and manipulating inhibitory synaptic plasticity in behaving mammals.

## Results

### Voltage imaging captures robust CCKBC dynamics during virtual reality (VR) behavior

Electrophysiological characterization of CCKBCs in awake animals has been limited due to the sparseness of their somata and historically limited genetic access; whole-cell or juxtacellular recordings from identified CCKBCs have been obtained in anesthetized rats^54,76^ but remain scarce in behaving animals^77^. The Sncg-Flpo line selectively labels CCKBCs^78^, and two-photon Ca^2+^ imaging in these mice indicated lower CCKBC activity during running^78^; however, since Ca^2+^ imaging lacks single-spike fidelity^79,80^, the spiking and subthreshold dynamics of CCKBCs during behavior remained to be determined.

Because CCKBC activity supplies the inhibition that is subject to eCB-mediated suppression, we first characterized CCKBC activity during spatial navigation. We expressed a Flp-dependent, soma-localized genetically encoded voltage indicator, somQuasAr6a^34,81^, in hippocampal CA1 CCKBCs of Sncg-Flpo mice^78^, and performed voltage imaging at 1 kHz while head-fixed mice navigated a virtual environment on a spherical treadmill (Figs. 1A, B, C). Optical recordings resolved individual action potentials during behavior (Fig. 1D). A spike-triggered autocorrelogram showed a refractory period (Fig. 1E), and the power spectral density of subthreshold signals with spikes digitally removed exhibited robust theta-rhythmicity (Fig. 1F), validating the optically detected spikes and subthreshold signals.

**Figure 1.**
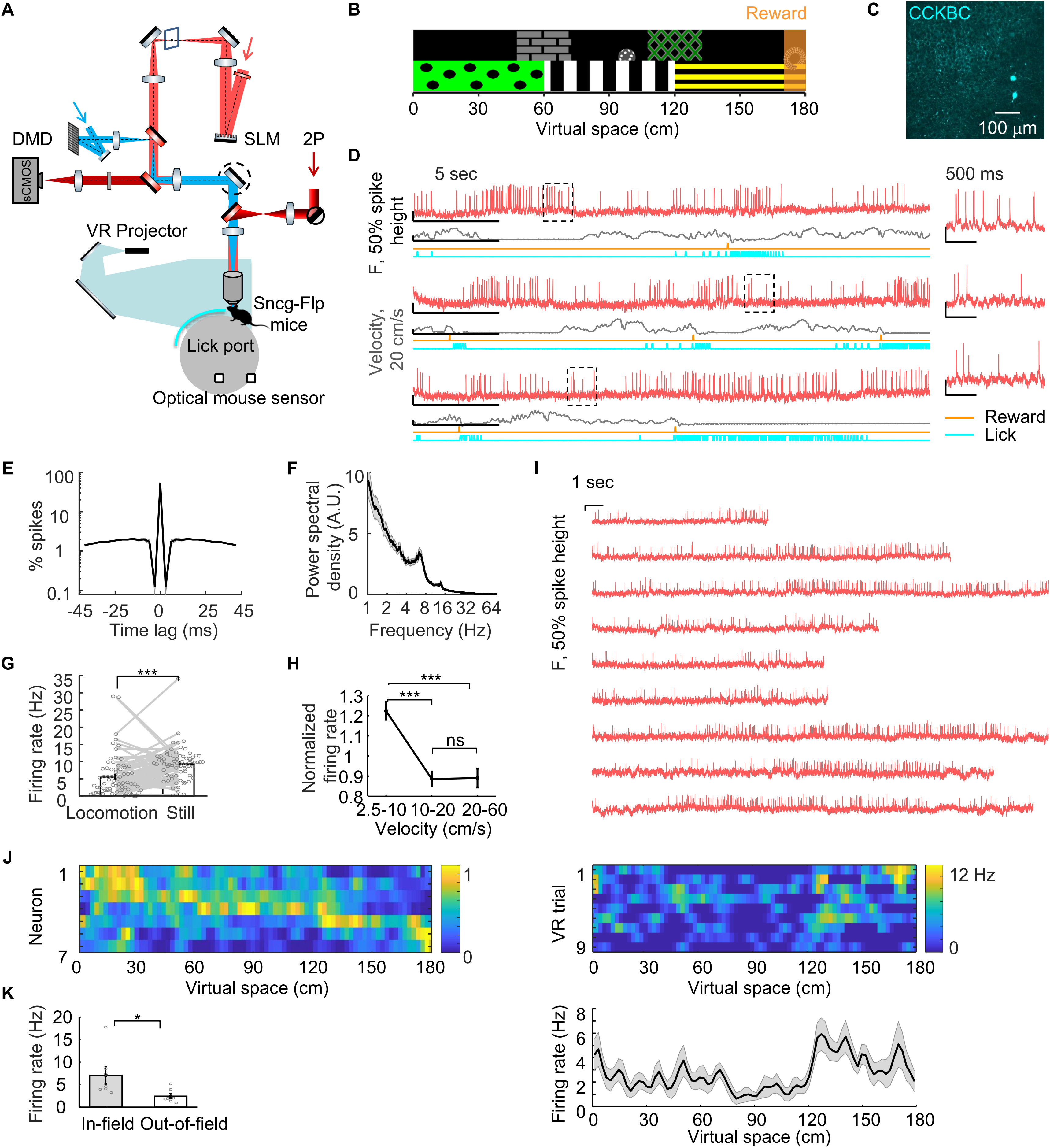
Voltage imaging captures robust CCKBC dynamics during virtual reality (VR) behavior. (**A**) Optical system and VR setup. Red: Holographic structured illumination for somQuasAr6a voltage imaging. Blue: micromirror-patterned illumination for optogenetic stimulation and pAce voltage imaging. 2P: two-photon imaging for CCKBC identification. Cyan and gray: VR rig. Details in STAR Methods. (**B**) Visual wall cues of the VR environment. Orange: reward zone at the end of the track. (**C**) Representative two-photon image showing CCKBCs expressing BFP (cyan). Scale bars, 100 μm. (**D**) Voltage imaging of CA1 CCKBCs during VR behavior. Red: single-trial unfiltered fluorescence traces of somQuasAr6a recorded at 1 kHz. Gray: running velocity. Orange: reward delivery. Cyan: licking. Right: expanded view of the boxed regions. (**E**) Spike autocorrelogram showing the refractory period (n = 81 cells, 5 mice). (**F**) Power spectrum of the subthreshold membrane potential with spikes digitally removed, showing oscillation peaking at ∼7 Hz. (**G**) Mean firing rate of CCKBCs during locomotion (>2.5 cm/s for ≥1 s) and still periods (≤2.5 cm/s for ≥1 s) (n = 73 cells, 5 mice). (**H**) Firing rate as a function of running velocity, normalized to each cell’s mean across the three velocity ranges (n = 51 cells with ≥2 s of data in every range, 5 mice). (**I**) Representative CCKBC with spatially tuned firing. Top: single-trial unfiltered fluorescence traces of all nine VR trials. Middle: firing rate of all VR trials across virtual space. Bottom: mean firing rate map. (**J**) Normalized firing rates of spatially tuned CCKBCs ordered by virtual space (n = 7 of 27 cells with ≥5 complete VR trials). (**K**) Mean firing rate inside and outside the place field. Two-sided paired-sample t-tests. *p ≤ 0.05, ***p ≤ 0.001; ns, not significant. All error bars and shading: SEM. See also Figure S1.

We observed striking differences in CCKBC activity between running and immobility. The firing rate of CCKBCs was lower during running compared with immobility (Figs. 1D, G, running: 5.48±0.68 Hz, immobility: 9.31±0.55 Hz, mean±SEM, *n* =73 cells, 5 mice, *p*=7.3×10^−7^, two-sided paired-sample *t*-test, all error ranges SEM unless otherwise specified), consistent with previous Ca^2+^ imaging data^78^. In contrast, the amplitude of their subthreshold theta oscillations was greater during running (Fig. S1; running: 10.7%±0.4% of spike height, immobility: 9.8%±0.4%, n=73 cells, 5 mice, p=0.001), suggesting stronger theta-rhythmic input even as spiking decreased. During locomotion, firing was highest at slow running speeds (2.5-10 cm/s, 6.36±0.75 Hz), decreased at intermediate speeds (10-20 cm/s, 5.57±0.74 Hz, p=4.6×10^−6^), but did not change further at 20-60 cm/s (5.51±0.86 Hz, vs 10-20 cm/s, p=0.95, two-sided paired-sample *t*-test on normalized firing rates, n=51 cells, 5 mice; Fig. 1H). To assess the unique contribution of each behavioral variable to CCKBC firing, we performed generalized linear model (GLM) analysis (Fig. S1, n = 51 cells, 5 mice, Methods). Running speed and licking were the only behavioral variables that significantly contributed to predicting firing in more cells than expected by chance (Fig. S1). Despite their reduced firing during locomotion, CCKBCs remained active during navigation, in agreement with in vivo electrophysiological recordings^43,54^, allowing us to examine whether this activity was spatially tuned.

Using standard spike-rate and spatial-information metrics^82^, we examined the spatial tuning of CCKBCs. Of cells with at least five complete VR trials, we identified 7 spatially tuned cells (Figs. 1I-J, *n*=7/27 cells, 5 mice; Methods). These cells exhibited higher firing rates in-field than out-of-field (in-field: 7.07±1.93 Hz, out-of-field: 2.44±0.58 Hz, *n*=7 cells, *p*=0.017, two-sided paired-sample *t*-test, Fig. 1K). Spatially tuned firing could in part reflect behavioral variables that covary with track position, such as running speed and licking (Fig. S1). Together, these recordings established robust CCKBC activity during navigation, with behavioral-state modulation and spatially tuned spiking dynamics, making them a potential source of perisomatic inhibition onto CA1 pyramidal cells during navigation.

### Center-surround optogenetic stimulation stably resolves CCKBC-to-PYR inhibitory synaptic transmission in behaving mice

Since CCKBCs remained active during navigation, we next sought to determine whether plateau potentials in pyramidal cells causally recruit DSI and how DSI is regulated on the behaviorally relevant timescale. Addressing this required an assay that (i) optically evokes CCKBC-to-PYR inhibition, (ii) controls postsynaptic pyramidal cell depolarization and plateau potential generation, and (iii) reads out subthreshold inhibitory postsynaptic potentials (IPSPs) with millivolt precision in behaving mice. To achieve this, we expressed the Flpo-dependent soma-localized excitatory opsin (fDIO-somCheRiff-P2A-tagBFP^72^) in CCKBCs and Cre-dependent (DIO) somQuasAr6a-P2A-somCheRiff^34,72,73^ in sparsely labeled pyramidal cells in Sncg-Flpo mice (Fig. 2A). To minimize optogenetic recruitment of surrounding pyramidal cells (see below), we used low-titer CaMKIIα-Cre virus to turn on expression of somQuasAr6a-P2A-somCheRiff in a sparse population of pyramidal cells. We then adapted a center/surround optogenetic stimulation paradigm previously used to reveal lateral inhibition in cortical layer 1 *in vivo*^72^. To assess the effect of optogenetic stimulation of surrounding pyramidal cells, we included a control condition replicating the experiments but in wild-type (WT) mice expressing somCheRiff in sparsely labeled pyramidal cells but lacking somCheRiff expression in CCKBCs (Fig. S2).

**Figure 2.**
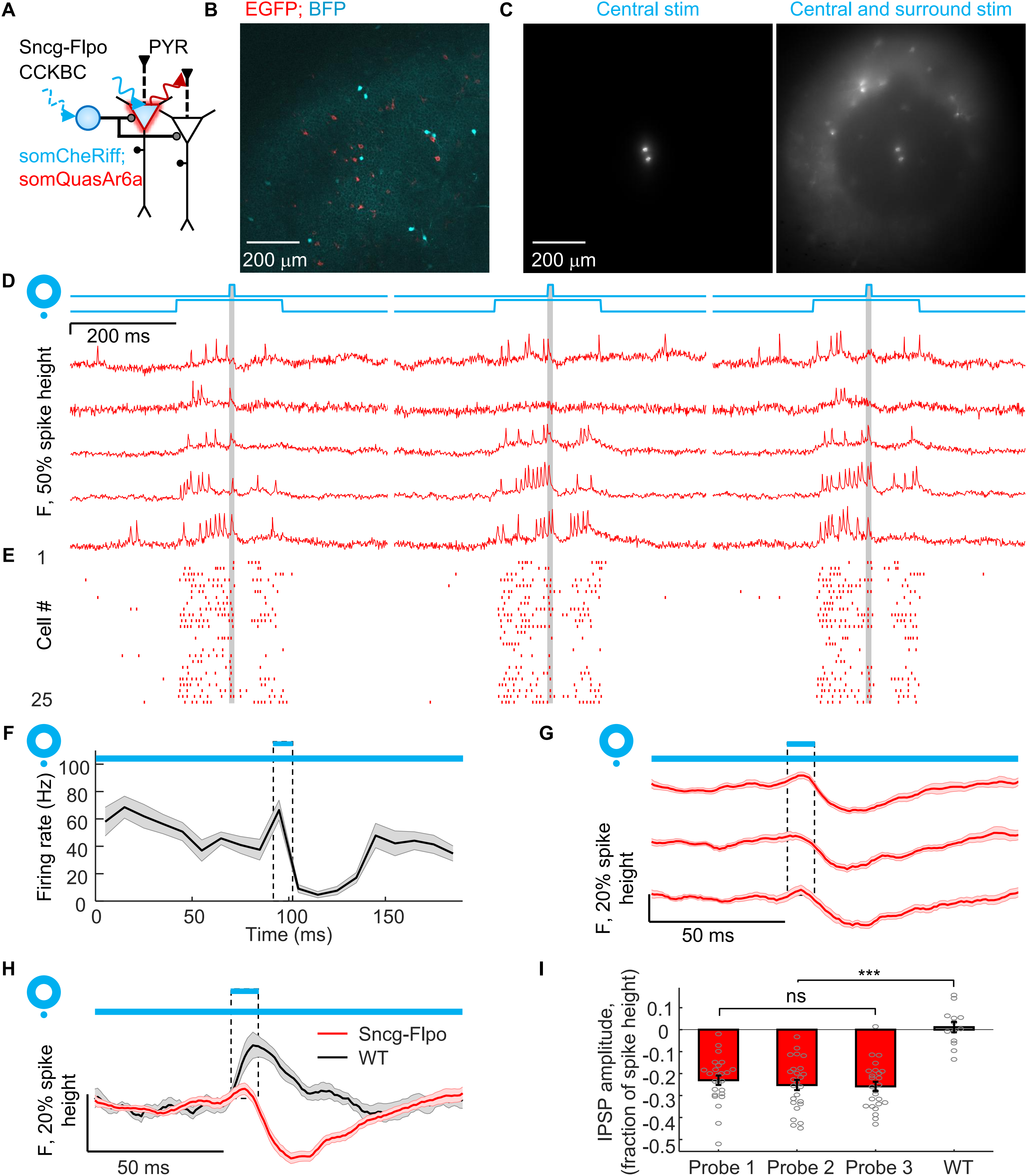
Center-surround optogenetic stimulation stably resolves CCKBC-to-PYR inhibitory synaptic transmission in behaving mice. (**A**) Optical assay of CCKBC-to-PYR synaptic function. In Sncg-Flpo mice, CCKBCs expressed Flpo-dependent somCheRiff, and sparsely labeled pyramidal cells co-expressed Cre-dependent somQuasAr6a and somCheRiff. (**B**) Representative two-photon image showing pyramidal cells expressing somQuasAr6a-P2A-somCheRiff (red) and CCKBCs expressing somCheRiff (cyan). Scale bars, 200 μm. (**C**) Epifluorescence images showing the center-surround illumination patterns in vivo. Scale bars, 200 μm. (**D**) Blue: center/surround optogenetic stimulation (repeated at 0.25 Hz). Red: single-trial unfiltered fluorescence waveforms from the central neurons under center/surround optogenetic stimulation. (**E**) Spike raster (n = 25 neurons, 6 mice). (**F**) Mean spike rate during central stimulation, before and after surround stimulation, n = 25 neurons, 6 mice. (**G**) Mean subthreshold voltage in all optogenetically depolarized central neurons before, during, and after surround stimulation, for probes 1-3 (top to bottom). (**H**) Mean subthreshold response in Sncg-Flpo mice (red) and WT mice lacking somCheRiff expression in CCKBCs (black). The brief positive transient in WT mice was consistent with scattered light reaching the central pyramidal cells. (**I**) IPSP amplitudes, normalized to spike height, for each of the three probes in Sncg-Flpo mice and for WT controls. ***p ≤ 0.001; ns, not significant. All error bars and shading: SEM. See also Figure S2.

To minimize optical crosstalk, we used a digital micromirror device (DMD) to deliver two optogenetic stimulus patterns^72^. The first pattern comprised small disks (diameter ∼10 μm) targeted individually to the central pyramidal cells (Figs. 2B, C). The second pattern comprised an annulus surrounding the central neurons (inner diameter ∼400 μm, outer diameter ∼900 μm) (Figs. 2B, C) to activate the surrounding CCKBCs. The annular dimensions were guided by anatomical reconstructions showing CA1 CCKBC axonal arbors extending over hundreds of micrometers^83,84^, so that the annulus recruited CCKBCs innervating the central pyramidal cells while minimizing direct illumination of those cells. To probe CCKBC-to-PYR inhibitory synaptic transmission, we applied a weak sustained optogenetic depolarization (200 ms, 0.9-2.7 mW/mm^2^, repeated at 0.25 Hz) to the central pyramidal cells to increase the driving force for inhibitory currents^85^ (Fig. 2D). Midway through the stimulation of central cells, a brief flash (10 ms, 0.9-2.7 mW/mm^2^) was applied to the annulus to evoke synchronized spiking of the surrounding CCKBCs.

Optogenetic stimulation of the central pyramidal cells evoked robust spiking (42.4±4.2 Hz, n = 25 neurons, 6 mice), and stimulation of the surrounding neurons transiently suppressed this spiking (6.9±2.3 Hz, p=5.5×10^−8^, two-sided paired-sample t test) (Figs. 2D-F). The mean fluorescence waveform following the annular flash showed robust hyperpolarization of the central neurons (-22.3%±1.5% of spike height) (Figs. 2G, H). The onset of hyperpolarization was approximately 10 ms from the annular flash onset (Fig. 2H), and the hyperpolarization reached its minimum 12.7±0.7 ms after the offset of the annular flash (n=25 neurons, 6 mice). In control experiments in wild-type (WT) mice without somCheRiff in CCKBCs, annular stimulation evoked a brief positive transient but no detectable hyperpolarization (Figs. 2H, I, Fig. S2, WT: 1.1%±2.4% of spike height, n=13 neurons, 4 mice; vs Sncg-Flpo: -22.3%±1.5%, p=3.2×10^−8^, two-tailed t test). The initial transient was consistent with light scatter from the annulus to the center^72^. These results confirmed that the IPSPs observed in Sncg-Flpo mice were not due to feedback inhibition from activation of surrounding pyramidal cells (Fig. S2). Together, the short latency of hyperpolarization and its absence in WT mice were consistent with optically triggered monosynaptic transmission from CCKBCs to pyramidal cells, although longer latency contributions from polysynaptic transmission may also occur^86^.

Furthermore, the probe-trial IPSPs remained stable across repeated probe trials (repeated at 0.25 Hz, Figs. 2G, I, probe 1: -23.0%±2.1% of spike height, probe 2: -25.2%±2.3%; probe 3: - 25.8%±2.1%; n=25 neurons, 6 mice, probe 1 vs probe 2: p=0.38; probe 1 vs probe 3: p=0.26; probe 2 vs probe 3: p = 0.83), providing a reproducible baseline for testing plateau-induced suppression of inhibition. Together, these results established that synchronous activation of CCKBCs was sufficient to elicit rapid inhibition onto pyramidal cells, and provided a reproducible optical assay for probing CCKBC-evoked inhibition in CA1 pyramidal cells in behaving mice.

### All-optical interrogation reveals that plateau induction evokes cell-specific, seconds-long suppression of CCKBC-to-PYR inhibition in behaving mice

Having established a stable probe of CCKBC-to-PYR inhibitory synaptic transmission, we next asked whether plateau potentials in a pyramidal cell causally suppress inhibition onto that cell, on what timescale, and whether the suppression is restricted to the cell that generated the plateau (Figs. 3A, B). Using the same center/surround configuration as above, we probed CCKBC-evoked IPSPs in CA1 pyramidal cells before versus after single-cell-targeted optogenetic stimulation of the same neurons (Fig. 3C). In mice running on the spherical treadmill out of the VR environment, we measured the baseline CCKBC-to-PYR IPSPs (Figs. 3C, D). We then delivered single-cell-targeted optogenetic stimulation of the CA1 pyramidal cells (500 ms, 3.9-13.0 mW/mm^2^) to induce plateau potentials, similar to naturally occurring plateau potentials^31,32,42^ (Figs. 3C, D). Finally, we measured the CCKBC-to-PYR IPSPs of the same CA1 pyramidal cells again at defined delays (2.5 – 10.5 s, relative to plateau induction onset; Figs. 3C, D).

**Figure 3.**
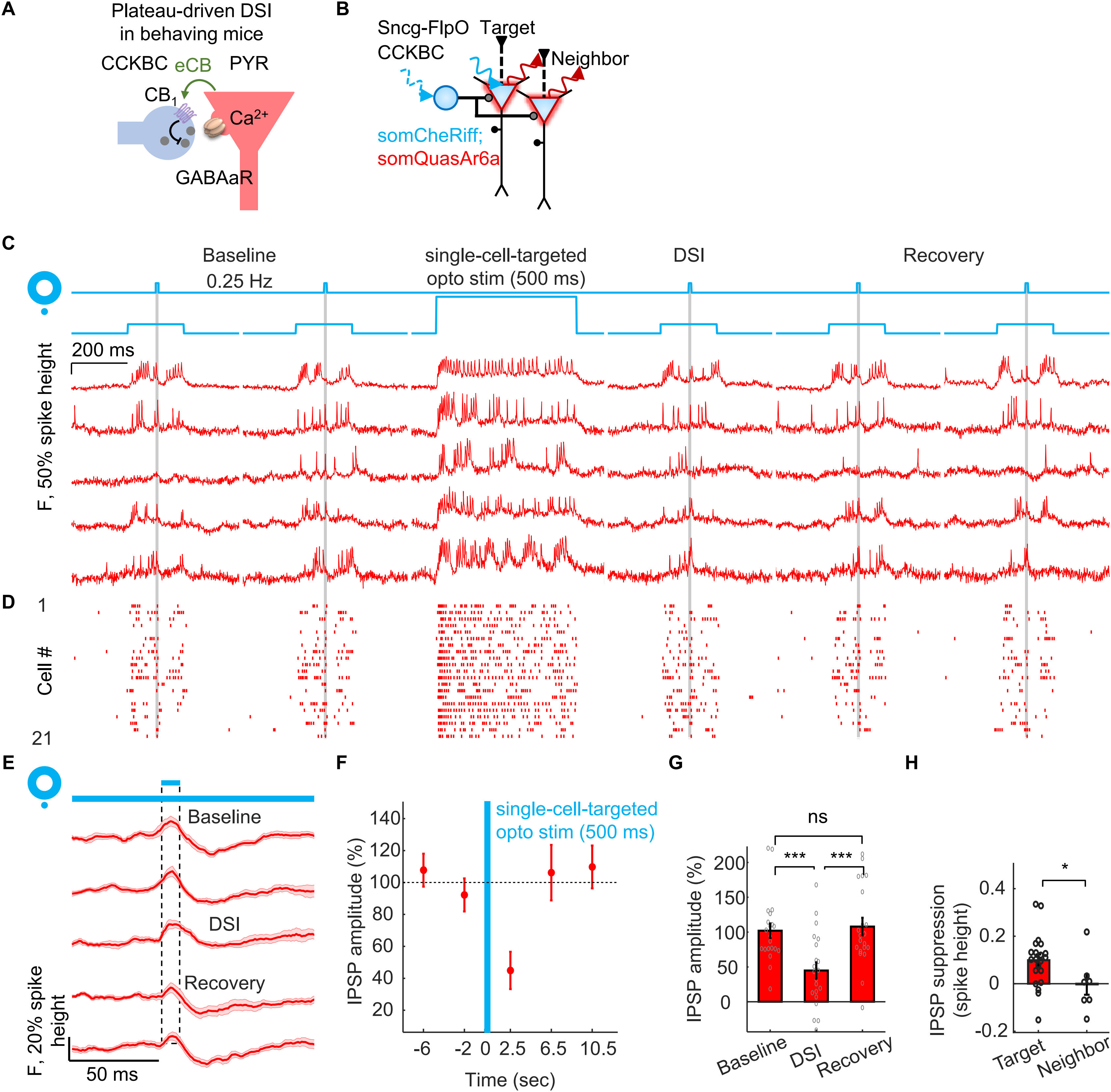
All-optical interrogation reveals that plateau induction evokes postsynaptic cell-specific, seconds-long suppression of CCKBC-to-PYR inhibition in behaving mice. (**A**) Schematic of depolarization-induced suppression of inhibition (DSI) at a CCKBC-to-PYR synapse. (**B**) All-optical assay for probing plateau-driven DSI in behaving mice. (**C**) Blue: center/surround optogenetic stimulation used to probe CCKBC-to-PYR synaptic transmission before and after an optically induced plateau potential. Red: single-trial unfiltered fluorescence waveforms from targeted pyramidal cells under center/surround optogenetic stimulation. (**D**) Spike raster (n = 21 neurons, 7 mice). (**E**) Mean subthreshold voltage for each IPSP probe before and after plateau induction. (**F**) IPSP amplitude, normalized to the mean of the two baseline probes, as a function of time relative to plateau induction onset. (**G**) IPSP amplitude (% of baseline) during baseline, DSI (2.5 s), and recovery (6.5 s and 10.5 s). (**H**) Change in IPSP amplitude at 2.5 s (post-plateau minus baseline, normalized to spike height) in targeted vs. non-targeted neighboring cells. *p ≤ 0.05, ***p ≤ 0.001; ns, not significant. All error bars and shading: SEM.

Optogenetic stimulation targeted to single pyramidal cells (500 ms, 3.9-13.0 mW/mm^2^) readily evoked spikes and plateau potentials that were clearly resolved via holographically targeted voltage imaging (Fig. 3C). Remarkably, the IPSPs were significantly suppressed at 2.5 s after plateau induction onset (Figs. 3C, E, post-plateau: 44.9%±11.7% of baseline, n=21 cells, 7 mice, p=1.3×10^−4^, two-sided paired-sample t test). Suppression was transient: IPSP amplitude recovered to baseline by 6.5 s (106.2±17.4% of baseline, p=0.73) and remained at baseline at 10.5 s (109.8±13.4% of baseline, p=0.48). Averaging these two recovery measurements within each cell yielded 108.0% ± 12.7% of baseline (Fig. 3G, p= 0.54, two-sided paired-sample t-test). In the absence of the 500-ms optogenetic stimulus to induce plateau potentials, IPSPs were stable across repeated probes (Fig. 2I).

To test whether suppression was specific to the targeted pyramidal cell, we induced plateau potentials in individual CA1 pyramidal cells while simultaneously imaging neighboring pyramidal cells (Fig. 3B). IPSP suppression was specific to cells receiving optogenetic stimulation, whereas neighboring pyramidal cells located 68±43 μm (mean±SD) from the targeted cell showed little change (Fig. 3H, target: post-plateau minus baseline: 0.105±0.024 of spike height; neighbor: −0.025±0.045 of spike height; n=21 targeted cells vs 7 neighboring cells, 4 mice; p=0.014, two-tailed t-test), arguing against a widespread change in circuit inhibition or disinhibition. Together, these results demonstrated that optogenetically induced plateau potentials in a single CA1 pyramidal cell were sufficient to evoke seconds-long suppression of inhibition selectively onto that cell in behaving mice.

### Endocannabinoid signaling mediates the plateau-induced suppression of CCKBC-to-PYR inhibition in behaving mice

To test whether the plateau-induced suppression was mediated by eCB signaling, we repeated the center/surround induction-and-probe assay after systemic administration of the CB_1_ inverse agonist rimonabant (2 mg/kg, intraperitoneally, [i.p.]; Figs. 4A, B). The ID_50_ for this drug in mice has been reported to range from 3–4.3 mg/kg^87^, implying partial block at the dose used (higher doses induce anxiety behavior^88^). Rimonabant did not significantly affect either the spontaneous spike rates of CA1 pyramidal cells or navigation behavior (Fig. S4, Fig. S5).

**Figure 4.**
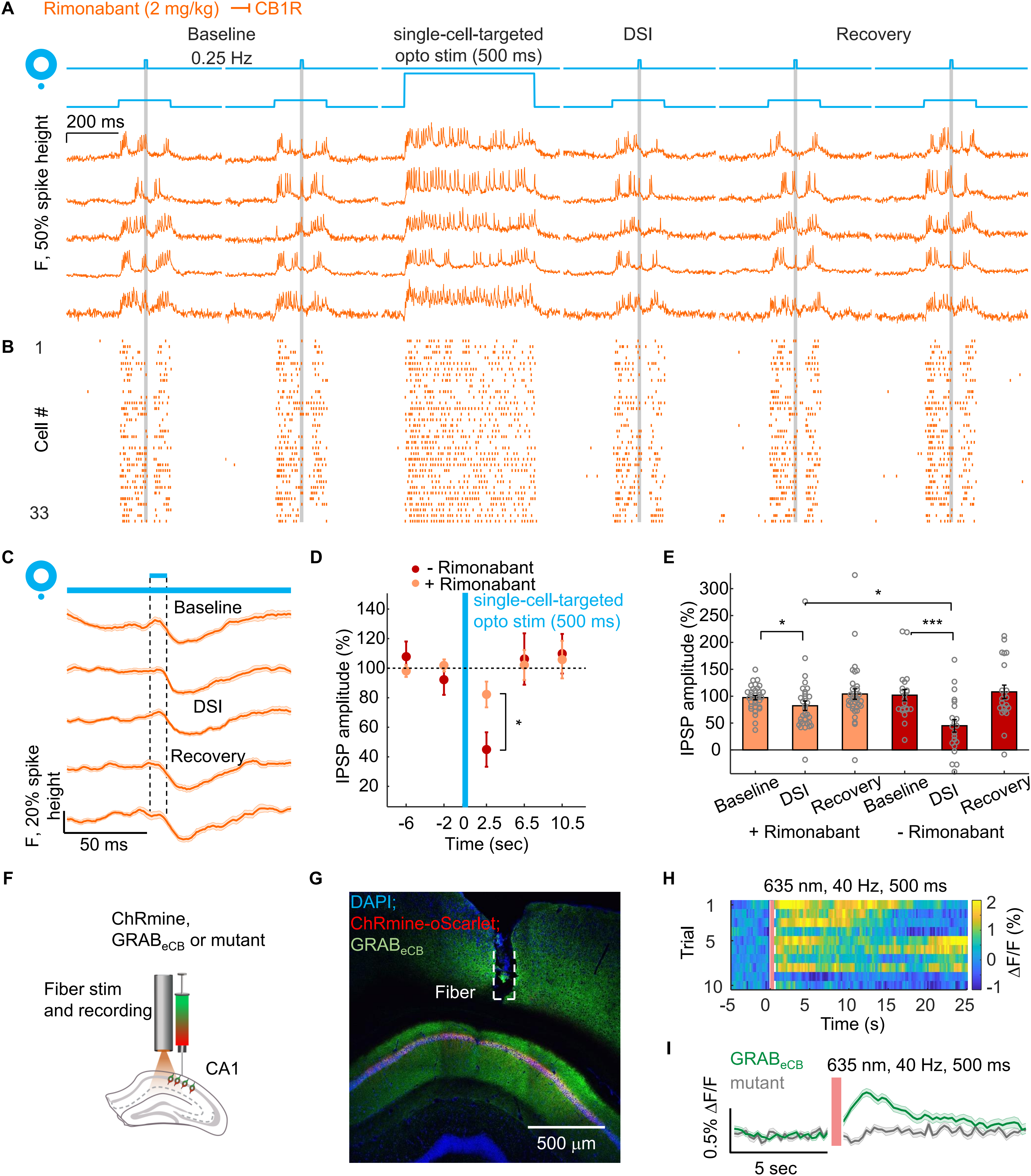
Endocannabinoid signaling is required for the inhibitory synaptic plasticity of CCKBC synapses in vivo. (**A-E**) DSI is attenuated by rimonabant in vivo. (**A**) Blue: center/surround optogenetic stimulation used to probe CCKBC-to-PYR synaptic transmission before and after an optically induced plateau potential. Orange: single-trial unfiltered fluorescence waveforms from targeted pyramidal cells after rimonabant administration. (**B**) Spike raster (n = 33 neurons, 3 mice). (**C**) Mean subthreshold voltage for each IPSP probe before and after plateau induction. (**D**) IPSP amplitude, normalized to the mean of the two baseline probes, as a function of time relative to plateau induction onset. Orange and red indicate recordings with and without rimonabant, respectively. The drug-free data are the same as in Fig. 3F. (**E**) IPSP amplitude (% of baseline) during baseline, DSI (2.5 s), and recovery (6.5 s and 10.5 s). The drug-free data are the same as in Fig. 3G. (**F**) Viral expression and simultaneous fiber photometry of eCB signals and optogenetic stimulation in CA1. (**G**) Confocal images of fixed brain slices showing fiber positioning and co-expression of ChRmine (red) and GRAB_eCB_ (green) in CA1. Scale bar: 500 μm (representative data; similar results n=3 preparations). (**H**) Heatmap of GRAB_eCB_ fluorescence changes across ten consecutive trials in one mouse, aligned to the onset of optogenetic stimulation (635 nm, 40 Hz, 500 ms). (**I**) Average optogenetic stimulation-evoked fluorescence changes in GRAB_eCB_ (green) and GRAB_eCB_-mutant (gray) during immobility. Red shaded bar: 500 ms optogenetic stimulation. *p ≤ 0.05, **p ≤ 0.01, ***p ≤ 0.001; ns, not significant. All error bars and shading: SEM. See also Figure S3, Figure S4, and Figure S5.

Under rimonabant, single-cell-targeted optogenetic stimulation (500 ms, 3.9-13.0 mW/mm^2^) induced plateau potentials as in previous experiments (Fig. 4A). Voltage imaging resolved CCKBC-evoked IPSPs before and after plateau induction as before (Figs. 4A–C, as in Fig. 3). Notably, rimonabant attenuated the suppression of CCKBC-evoked IPSPs following plateau induction (Figs. 4C–E). At the first post-induction probe, 2.5 s after induction onset, IPSP amplitudes were 82.2%±8.7% of baseline with rimonabant, compared with 44.9%±11.7% without the drug (Figs. 4D, E; rimonabant: n=33 cells, 3 mice; vs no drug: n=21 cells, 7 mice; p = 0.01, two-tailed t-test). IPSP amplitudes returned toward baseline at subsequent probes in both conditions (Figs. 4D, E). Thus, eCB signaling was largely responsible for the plateau-induced suppression of CCKBC-to-PYR inhibition. A small residual suppression remained under rimonabant (Fig. 4E, 17.8%±8.7%, p=0.05, two-sided paired-sample t-test), consistent with partial block at the dose used, although we cannot rule out other contributions.

We next sought to address whether brief BTSP-like depolarization of CA1 pyramidal cells was sufficient to trigger eCB mobilization in behaving mice. The genetically encoded eCB reporter GRAB_eCB_, based on the CB_1_ receptor and a circularly permuted fluorescent protein, enables the recording of eCB dynamics with second-resolution kinetics *in vivo*^89^. We therefore co-expressed GRAB_eCB_ and the red-shifted soma-localized excitatory opsin ChRmine^34,90^ in hippocampal CA1 (Fig. 4F). Confocal imaging of fixed brain slices confirmed co-expression of GRAB_eCB_ and ChRmine in the CA1 pyramidal layer (Fig. 4G). We implanted a fiber (200 μm diameter, 0.39 numerical aperture, 3 mm long) for optically monitoring eCB dynamics^91^ while simultaneously delivering red light to stimulate CA1 neurons in awake behaving mice. We included control mice co-expressing ChRmine and eCBmut^89^, a non-responsive mutant of the sensor. eCB signals rose at movement onset (Fig. S3; GRAB_eCB_ peak ΔF/F: 0.62%±0.12%, mean±SEM, n=488 trials, 3 mice; eCBmut peak ΔF/F: 0.08%±0.01%, mean±SEM, n=91 trials, 2 mice), consistent with previously reported running-associated eCB signaling in the hippocampus^89^.

To minimize movement-related confounds, we delivered optogenetic stimulation during immobility and restricted the analysis to trials without locomotion (Methods). Optogenetic stimulation of CA1 neurons (635 nm, 500 ms, 40 Hz, 3 mW) triggered eCB mobilization in CA1 (Figs. 4H, I, peak ΔF/F: 0.48%±0.14%, mean±SEM, n=117 trials, 3 mice) without evoking locomotion (Fig. S3), indicating that depolarization of CA1 neurons can induce eCB mobilization in behaving mice. The evoked transient arose rapidly following the optogenetic stimulation, peaked approximately 2.1 s after stimulation onset and decayed with an apparent time constant of approximately 4 s (Fig. 4I). Considering the second-resolution kinetics of the GRAB_eCB_ sensor^89^, these measurements establish rapid eCB mobilization but do not directly resolve the decay of the underlying eCB signals. Nonetheless, the fluorescence transient evolved on a seconds-long timescale, consistent with the plateau-induced IPSP suppression (Fig. 3). Control mice co-expressing eCBmut^89^ and ChRmine showed a negligible stimulation-induced response (Fig. 4I, eCBmut peak ΔF/F: 0.09%±0.04%, mean±SEM, n=29 trials, 2 mice), confirming that the signals were not optical artifacts. These recordings demonstrate activity-evoked eCB signaling in CA1 in awake mice. Together with the attenuation of plateau-induced IPSP suppression by rimonabant, these findings support eCB–CB_1_ signaling as a mechanism contributing to CCKBC-to-PYR inhibitory synaptic plasticity in behaving mice.

### Optogenetic activation of CCKBCs attenuates plateau potentials and impairs rapid place field formation

These results demonstrated that plateau potentials causally induce eCB-mediated suppression of CCKBC-to-PYR inhibition. This transient suppression of inhibition could amplify the plateau potentials, which are hypothesized to provide the instructive signal^92^ driving BTSP, thereby contributing to rapid place field formation. Disinhibition could also promote excitatory synaptic potentiation^93,94^ by sustaining the input-specific signals underlying the eligibility traces^95^ at CA3-to-CA1 synapses or by facilitating the expression of plasticity. Because DSI depends on presynaptic activity and can be overcome by strong CCKBC firing^96^, we reasoned that driving CCKBCs during plateau induction could counteract this disinhibition. We therefore tested how optogenetic activation of CCKBCs during plateau induction affected plateau potentials and subsequent place field formation.

We have previously shown that in mice navigating a virtual-reality environment, targeted optogenetic activation of individual CA1 cells at specific places induced stable representations of these places in the targeted cells^34^. Here we used the same strategy and performed closed-loop, CA1-targeted optogenetic stimulation at specific locations with and without concurrent optogenetic activation of CCKBCs in two blocks within a single behavior session (Fig. 5A). For the first block, mice first ran 20 trials without stimulation (*Pre* epoch, Figs. 5A, D), whereupon 300 ms CA1-targeted optogenetic stimulation was delivered at the 90 cm location for 10 trials together with annular stimulation of surrounding CCKBCs (*Stim with CCKBC activation* epoch, Figs. 5A, B), followed by 30 trials without stimulation (*Post I* epoch, Figs. 5A, D). In the second block, the same cell received 300 ms stimulation at the same location for the same number of stimulation trials without CCKBC activation (*CA1 cell-targeted stim* epoch, Figs. 5A, B), followed by 30–50 further trials without stimulation (*Post II* epoch, Figs. 5A, D). Importantly, control sessions replicating the temporal structure of the experiment with single-cell-targeted stimulation alone in both blocks showed no difference in induced place field strength between blocks^34^.

**Figure 5.**
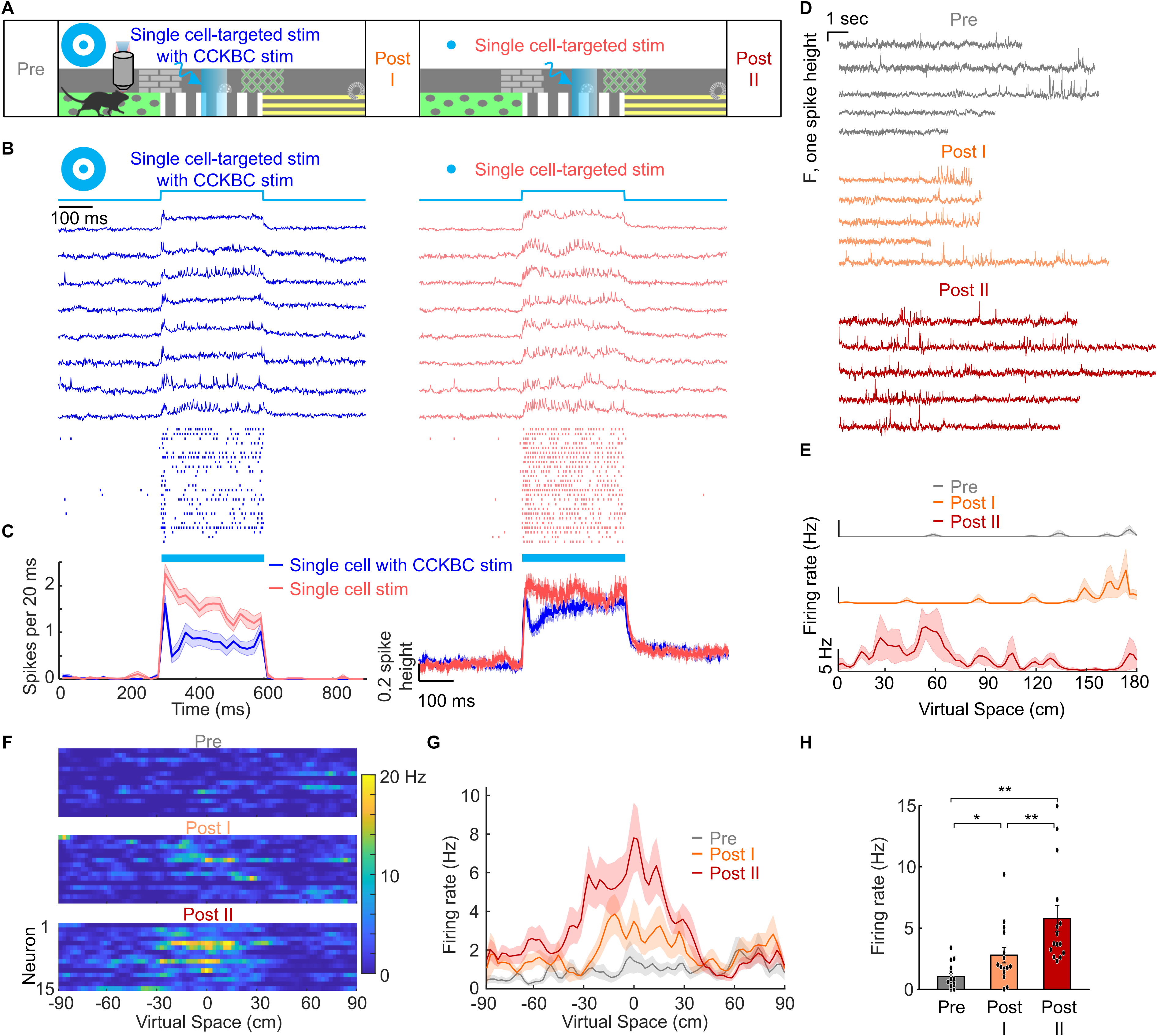
Optogenetic activation of CCKBCs truncates plateau potentials and impairs rapid place field formation. (**A**) Closed-loop single-cell-targeted optogenetic stimulation at specific locations with or without surround optogenetic activation of CCKBCs. (**B**) Paired recordings of center-stimulation-induced plateau potentials from pyramidal cells, either with (blue) or without (light red) surround optogenetic stimulation. (**C**) Left: Population-average firing rates in response to center (light red) or center-surround (blue) stimulation. Right: Population-average membrane potential in response to center (light red) or center-surround (blue) stimulation. (**D**) One example cell: fluorescence traces as a function of time for VR trials in the Pre, Post I, and Post II epochs. (**E**) Average firing rate maps for the cell shown in (D). Gray: Pre. Orange: Post I. Dark red: Post II. (**F**) Firing rates of all cells (n=15 cells). Optogenetic stimulation locations were aligned at 0 cm. (**G**) Average firing rate maps of n=15 cells aligned at 0 cm. (**H**) Quantification of firing rate from -30 to +20 cm relative to the optically-stimulated location for Pre, Post I and Post II epochs. *p ≤ 0.05, **p ≤ 0.01, ***p ≤ 0.001. All error bars and shading: SEM.

Single-cell-targeted stimulation evoked sustained plateau-associated spiking, and concurrent annular CCKBC stimulation reduced this spiking in the same cells (Figs. 5B, C, 1.56±0.09 versus 0.83±0.12 spikes per 20 ms, n=25 cells, 7 mice, p=1.5×10^−7^, two-sided paired-sample t-test; the dataset included recordings obtained outside the behavioral task from mice that had not learned to navigate the virtual track). The membrane potentials also showed a clear difference: single-cell-targeted stimulation led to broad depolarizations underlying plateau-driven complex spikes, whereas concurrent annular CCKBC stimulation led to a peak in potential followed by an ∼100 ms inhibition (Fig. 5B, C). During the first 150 ms of stimulation, concurrent CCKBC activation reduced the mean depolarization by 29.3% (0.82±0.04 versus 0.58±0.06 of spike height, p=5.2×10^−4^, two-sided paired-sample t-test). Annulus stimulation of CCKBCs could also alter local circuit activity, for example, through inhibiting PVBC^86^; however, such an effect would disinhibit the pyramidal cells. Thus, activation of CCKBCs suppressed both the spiking and subthreshold components of the plateau response.

We next examined how CCKBC activation affected subsequent place field formation. CA1-targeted optogenetic stimulation with concurrent activation of CCKBCs induced a modest increase in spatially modulated firing (Figs. 5D-H, firing rates from -30 to +20 cm relative to the optically-stimulated location, Pre: 1.1±0.3 Hz, Post I: 2.8±0.6 Hz, n=15 cells, 4 mice, p=0.02, two-sided paired-sample t test). The same cells recorded in the same behavior session in the absence of optogenetic activation of CCKBCs developed place-field plasticity in the second block (Figs. 5D-H, Post II: 5.8±1.1 Hz, Post II vs. Post I, p = 0.001, Post II vs. Pre, p = 0.001, two-sided paired-sample t test), consistent with our previous findings on optogenetically induced place field formation^34^. Together, these results demonstrate that driving CCKBC activity during plateau induction reduces plateau-driven spiking and impairs rapid place field formation, suggesting that suppression of CCKBC-mediated inhibition contributes to the efficacy of BTSP in behaving mice.

### Endocannabinoid signaling is required for robust and rapid place field formation

These results demonstrated that optogenetic activation of CCKBCs impaired rapid place field formation but did not establish that eCB-mediated suppression of CCKBC-to-PYR inhibition is required for rapid place field formation. To test whether CB_1_ signaling contributes to rapid place field formation, we performed place field induction after systemic administration of the CB_1_ inverse agonist rimonabant (2 mg/kg, intraperitoneally, [i.p.]), using saline as the control condition (Figs. 6A, B). Rimonabant attenuated plateau-induced suppression of CCKBC-to-PYR inhibition (Fig. 4). Under both conditions, we delivered 300 ms single-cell-targeted optogenetic stimulation to the same CA1 pyramidal cells at the 90 cm location on the virtual track for 20 trials, as in previous studies^34^ (Figs. 6A, B). Voltage imaging monitored spiking and subthreshold dynamics before, during, and after targeted optogenetic stimulation of the same cells under rimonabant and saline during VR behavior (Figs. 6C, D).

**Figure 6.**
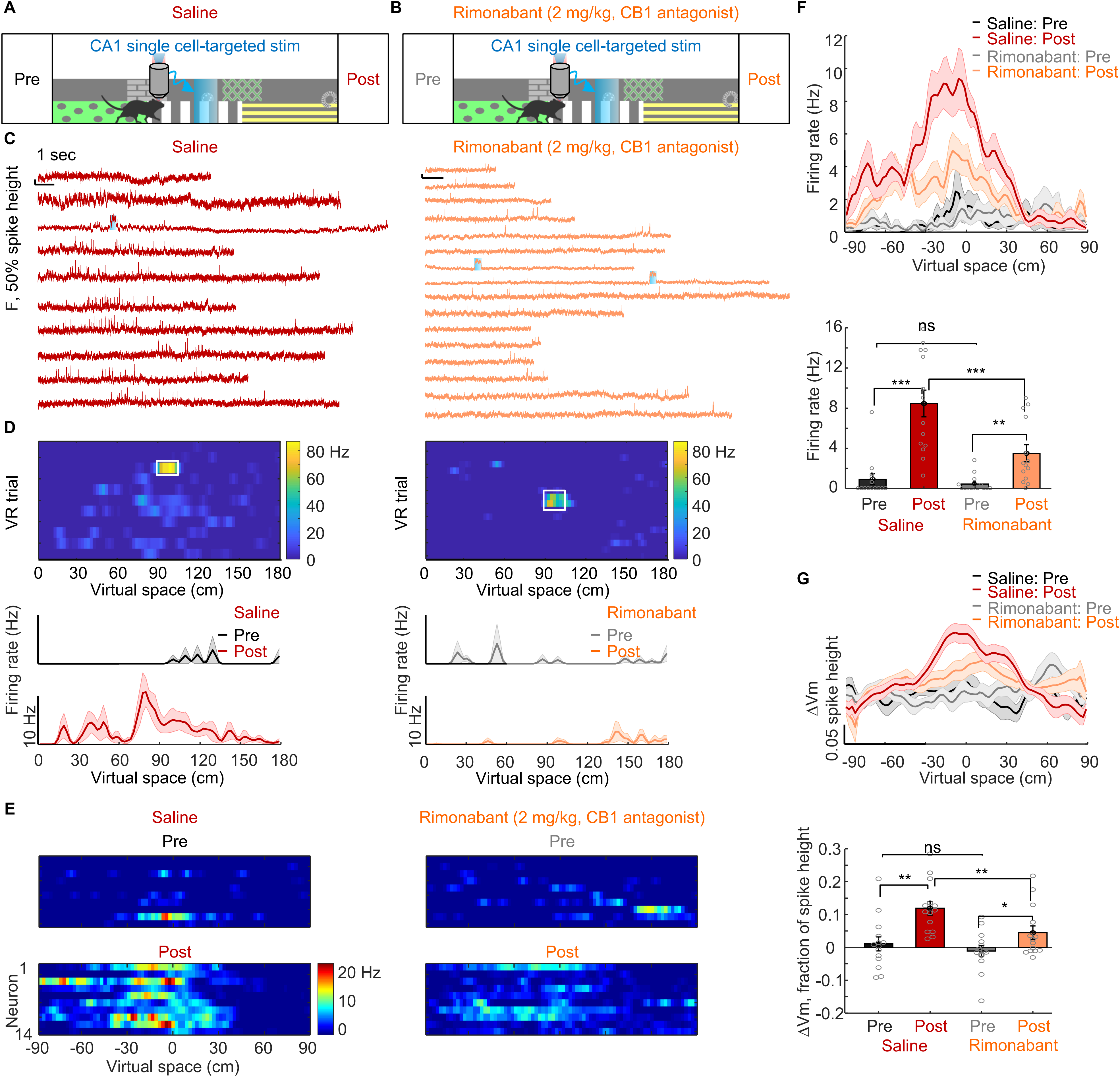
Endocannabinoid-mediated disinhibition as a mechanism for robust and rapid place field formation. (**A, B**) Closed-loop single-cell-targeted optogenetic stimulation at specific locations under saline (A) or rimonabant (B). The same cells were imaged under both conditions. (**C**) One example cell: fluorescence traces as a function of time for VR trials pre-, during, and post-optogenetic stimulation under saline (left) and rimonabant (right). Blue shaded boxes: 300ms targeted optogenetic stimulation at 90 cm. (**D**) Firing rate of all VR trials (pre-, during, and post-optogenetic stimulation) across virtual space for the cell shown in (C). White: 300-ms targeted optogenetic stimulation at the 90 cm location. Bottom: Average firing rate maps pre- and post-optogenetic stimulation for the cell shown in (C). Left: saline; Right: rimonabant. (**E**) Firing rates of all cells (*n*=14 cells) under saline and rimonabant. Optogenetic stimulation locations were aligned at 0 cm. (**F**) Top: average firing rate maps of n=14 cells aligned at 0 cm. Bottom: quantification of firing rate 10-30cm before the optically-stimulated location for Pre and Post epochs. (**G**) Top: Mean subthreshold membrane potential of *n*=14 cells aligned at 0 cm. Bottom: subthreshold membrane potential 10-30 cm before the optically-stimulated location. *p ≤ 0.05, **p ≤ 0.01, ***p ≤ 0.001, ns, not significant. All error bars and shading: SEM. See also Figure S4 and Figure S5.

Behavioral performance did not differ between rimonabant and saline conditions (Fig. S4). Spontaneous spike rates measured across the virtual track before induction were also similar (Fig. S5, saline: 0.59±0.21 Hz, rimonabant: 0.79±0.25 Hz, n=14 cells, 5 mice, p = 0.31, two-sided paired-sample t test). Control experiments with rimonabant showed that place cells were present under rimonabant, with a mean in-field firing rate of 8.69±0.99 Hz and a mean place field width of 39.0±4.5 cm (Fig. S5, n = 20 place cells/87 cells, 2 mice). These place cell properties are comparable to those of cells recorded without rimonabant^34^, suggesting that CA1 pyramidal cells can express spatially selective firing during CB_1_ blockade.

Under saline, targeted optogenetic stimulation induced spatially modulated firing that persisted during subsequent trials without stimulation (Figs. 6C–F; firing rates 10-30 cm before the optogenetic stimulation location, Pre: 0.91±0.54 Hz, Post: 8.46±1.33 Hz, n=14 cells, 5 mice, p=6.8×10^−5^, two-sided paired-sample t test). Under rimonabant, the same cells exhibited a much smaller but significant increase in spatially modulated firing (Figs. 6C–F; rimonabant, Pre: 0.43±0.22 Hz, Post: 3.49±0.85 Hz, p=0.002; two-sided paired-sample t test). Post-induction firing rates were significantly lower under rimonabant than under saline (Fig. 6F; 3.49±0.85 Hz vs 8.46±1.33 Hz, p=7.5×10^−4^, two-sided paired-sample t test). Thus, CB_1_ receptor blockade attenuated, but did not abolish, rapid spatial firing plasticity.

The attenuation of rapid place-field plasticity under rimonabant was accompanied by weaker subthreshold potentiation. Under saline, optogenetic induction of place fields produced a spatially localized increase in subthreshold depolarization around the stimulation location (Fig. 6G, Pre: 1.1%±2.1% of spike height, Post: 11.9%±2.0% of spike height, p=0.008, two-sided paired-sample t test). The same cells under rimonabant showed much lower subthreshold depolarization compared to the saline condition, but significantly higher compared to the pre-induction epoch, suggesting a partial inhibition of plasticity by CB_1_ blockade (Fig. 6G, rimonabant Pre: -1.1%±1.7% of spike height, Post: 4.5%±2.1% of spike height, rimonabant Post vs. saline Post, p = 0.006, rimonabant Post vs. rimonabant Pre, p = 0.04, two-sided paired-sample t test). We speculate that this residual potentiation may arise from the partial block at the dose used, or from the repeated plasticity induction protocol: with 20 induction laps, plasticity may accumulate even when eCB signaling is blocked, consistent with a model in which disinhibition enhances synaptic potentiation and accelerates BTSP (see below). Together, these results show that CB_1_ receptor blockade attenuated both the spiking and subthreshold components of the induced place fields, and establish that eCB-mediated disinhibition is a key mechanism for full induction of robust and rapid place field plasticity in CA1.

### Endocannabinoid-mediated disinhibition enhances simulated BTSP

To determine how suppression of inhibition could affect place field formation, we constructed a simple conductance-based numerical model of the hippocampal circuit. The model contained a CA1 pyramidal neuron receiving spatially tuned CA3 inputs^31,97^ and perisomatic inhibition^98^ (Figs. 7A, B, Table S1, Methods). Synaptic plasticity followed the established behavioral timescale plasticity model, in which the synaptic change was determined by the existing synaptic weight and the overlap of CA3-input-specific eligibility traces and a global instructive signal driven by plateau-associated depolarization^31,97^ (Fig. 7C). We incorporated DSI as a postsynaptic activity-dependent process that transiently reduced CCKBC-mediated inhibitory inputs^98^. Guided by previously reported DSI kinetics at CCKBC-to-PYR synapses in hippocampal slices^96^, we calibrated the DSI model against our in vivo measurements of suppression and recovery of CCKBC-to-PYR inhibition (Fig. 3F and Fig. S6). The model predicted that a 300-ms plateau-inducing stimulus transiently suppressed CCKBC-mediated inhibition by up to 62.7%, followed by recovery toward baseline over several seconds (Fig. 7D).

**Figure 7.**
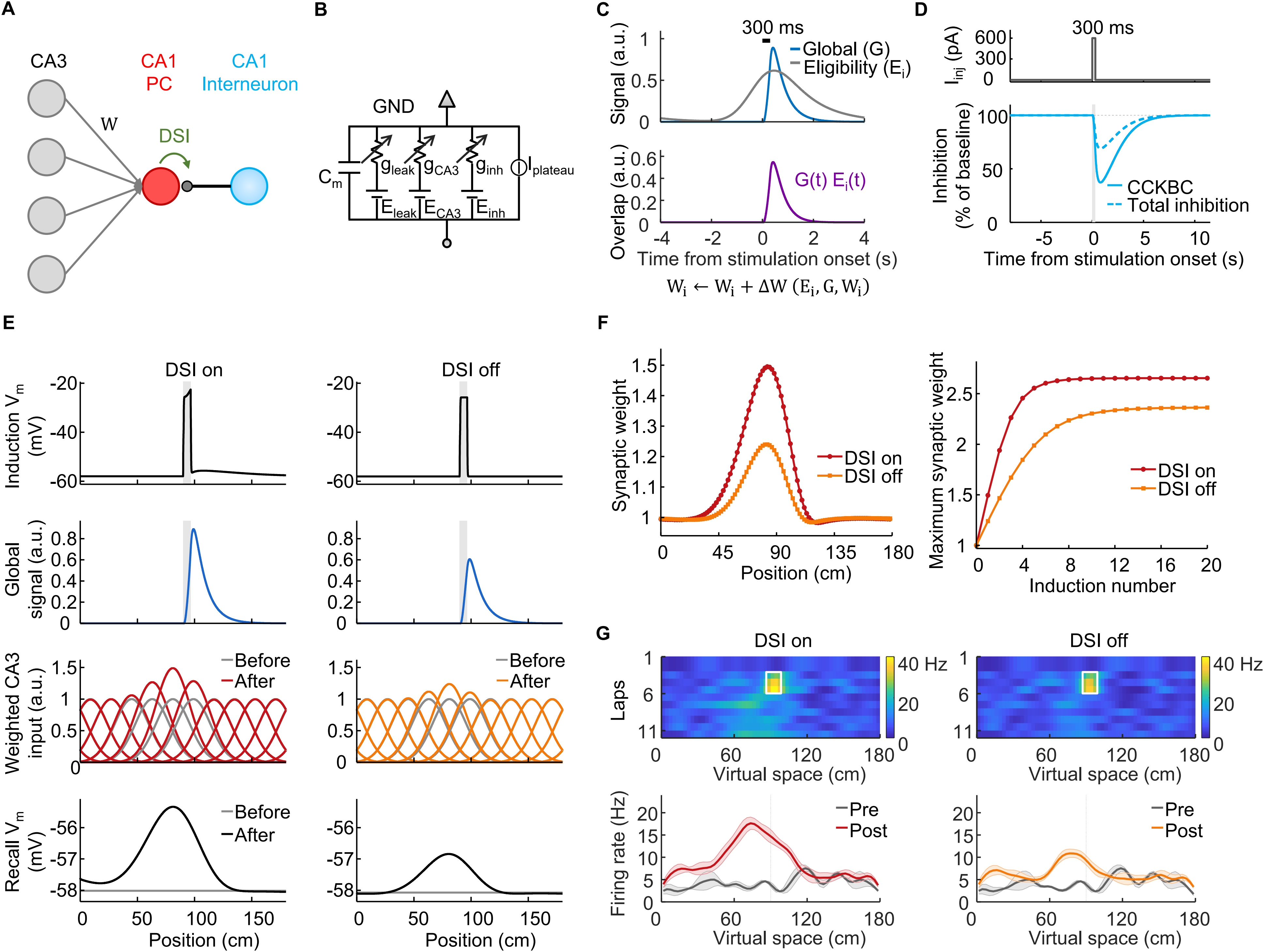
Endocannabinoid-mediated disinhibition enhances simulated BTSP. (**A**) Model of the hippocampal circuit. A CA1 pyramidal neuron receives spatially tuned excitatory inputs from CA3 and perisomatic inhibition. (**B**) Conductance-based model for CA1 pyramidal neurons. (**C**) BTSP learning rule. Top, global instructive signal (G, blue) and input-specific eligibility trace (E_i_, gray) for an example CA3 input. Bottom, overlap of the two signals (purple). The change in synaptic weight depends on this overlap and the initial synaptic weight (W_i_). (**D**) Simulated time course of DSI. Top, plateau-inducing current injection (600 pA, 300 ms). Bottom, CCKBC-mediated inhibition (solid line) and total inhibition (dashed line), normalized to their respective baseline levels. (**E**) Simulated place field induction with DSI on (left) or off (right). From top to bottom, membrane potential during induction, global instructive signal, weighted CA3 inputs before and after a single induction, and membrane potential during recall before and after induction. (**F**) Left, synaptic weights of 100 CA3 inputs as a function of their place field centers after a single induction. Right, maximum synaptic weight across successive inductions with DSI on (red) or off (orange). (**G**) Simulated place field induction with DSI on (left) or off (right). Top, firing rate maps before, during, and after three induction trials. White boxes indicate plateau induction. Bottom, average firing rate maps before (Pre) and after (Post) induction. All error bars and shading: SEM. See also Figure S6.

We simulated rapid place field formation using a brief depolarizing current (600 pA, 300 ms) delivered at a specific location (Fig. 7E). The depolarization generated a global signal and also recruited DSI. This coupling created positive feedback in which disinhibition further increased depolarization and amplified the global instructive signal (peak amplitude, 0.89 vs. 0.61 a.u. with and without DSI, respectively). Thus, DSI could increase the overlap between the CA3-input-specific eligibility traces and the global instructive signal without changing the synaptic plasticity rule.

We next compared synaptic potentiation with and without DSI while keeping the CA3 inputs, induction current, and synaptic plasticity rule unchanged. A single induction produced approximately twice as much peak synaptic potentiation with DSI as without it (Fig. 7F, maximum increase in synaptic weight, 49.5% vs. 24.0%). DSI enhanced potentiation after a single induction across the range of voltage thresholds and slopes tested for the global instructive signal (Fig. S6). Across repeated inductions, peak synaptic weights increased more rapidly with DSI, reaching half of their respective maximal potentiation in fewer than two inductions with DSI versus more than three inductions without DSI (Fig. 7F and Fig. S6). The model predicted a higher saturation level with DSI than without it (maximum synaptic weight after 20 inductions, 2.65 vs. 2.36, from an initial weight of 1), indicating that disinhibition can increase both the rate and extent of simulated synaptic potentiation, although potentiation remained possible without DSI.

We then modeled place field formation with and without DSI. After three plateau induction trials, the model developed a pronounced place field with DSI, whereas induction without DSI produced weaker spatial firing (Fig. 7G; peak post-induction firing rate, with DSI: 17.6 Hz; without DSI: 10.9 Hz), recapitulating the attenuation of place field formation observed with optogenetic activation of CCKBCs (Fig. 5) and pharmacological blockade of CB_1_ receptors (Fig. 6).

In this model, disinhibition modulated synaptic plasticity through the global instructive signal, while eligibility traces remained exclusively determined by CA3 activity. These simulation results suggest that activity-dependent disinhibition can function as positive feedback that amplifies the plateau-driven instructive signal, enhances excitatory synaptic potentiation, and facilitates rapid place field formation.

## Discussion

Here, with spatially patterned light illumination and high-sensitivity genetically targeted all-optical recording and manipulation of membrane voltage, we quantitatively measured and manipulated inhibitory synaptic transmission and plasticity at identified CCKBC-to-PYR inhibitory synapses while controlling pyramidal cell activity and place field induction during behavior. Through all-optical induction and recording of inhibitory synaptic plasticity, we found that plateau potentials causally induce eCB-mediated suppression of CCKBC-to-PYR inhibition, that this suppression is restricted to the plateau-firing pyramidal cell and operates on a behavioral timescale of several seconds, and that eCB signaling is required for full induction of rapid place field formation. These results identified an inhibitory synaptic plasticity mechanism as a gate regulating rapid place field formation. The approach described here enabled an integrative, multi-scale analysis of well-defined cellular-resolution synaptic and circuit dynamics during behavior and can be applied more broadly to the synaptic plasticity mechanisms underlying learning and memory in behaving mammals.

How could transient suppression of inhibition lasting only seconds influence the rapid formation of persistent place fields? Our modeling suggests that eCB-mediated suppression of inhibition can enhance the instructive signal generated by plateau potentials. By reducing inhibition onto the plateau-firing pyramidal cell, eCB signaling could create a positive feedback loop that reinforces plateau-associated depolarization and amplifies the instructive signal. In our model, with the same CA3 inputs and synaptic plasticity rule, this feedback approximately doubled peak synaptic potentiation after a single induction (Fig. 7F). Across repeated inductions, disinhibition increased both the rate and extent of synaptic potentiation, although potentiation remained possible in the absence of DSI, which may help explain the residual place field potentiation observed following repeated induction under CB_1_ receptor blockade (Fig. 6). Thus, a transient change in inhibition could leave a lasting trace by regulating how rapidly and to what extent excitatory synapses are strengthened during learning.

Because the suppression we observed was restricted to the cell that fired the plateau, this postsynaptic cell-specific disinhibition could favor activated pyramidal cells over neighboring cells in a circuit with feedback inhibition, supporting winner-take-all dynamics and sparse coding^54^. In our model, CA3-driven eligibility traces were held fixed with and without DSI. Additional contributions of eCB-mediated suppression of inhibition through actions on the eligibility traces^95^ or on the expression of plasticity were not modeled and remain to be tested. Distinguishing these mechanisms will require spatiotemporally restricted control of eCB signaling^99,100^ at individual synapses and at defined phases of plasticity rather than only during induction.

Beyond its role in rapid place field induction, eCB-mediated suppression of inhibition may also contribute to longer-term inhibitory plasticity and facilitate the integration of newly formed place cells into existing networks. The suppression we measured was transient, recovering within seconds of each plateau (Figs. 3 and 4), indicating that our induction protocols recruited transient eCB-mediated inhibitory plasticity. *In vitro* studies have identified eCB-mediated long-term depression of inhibition (iLTD) lasting minutes to hours^19,101–106^. Furthermore, a recent study using ex vivo electrophysiology found that CCKBC inhibition of *Fos*-activated pyramidal cells is weakened after mice engage in spatial exploration of novel environments^51,107^. CCKBCs have also been implicated in balancing CA1 ensemble reactivation during memory consolidation^108^. However, the physiological conditions that induce long-term depression of eCB-sensitive inhibition *in vivo*, its time course, and its role in learning and place cell maintenance remain largely unclear. Because the optical approach described here can track synaptic strength and plasticity longitudinally, it may allow for detailed study of how inhibitory synaptic plasticity over longer timescales contributes to different stages of learning in the course of future exploration.

Although we focused on eCB-mediated DSI at CCKBC-to-PYR synapses, eCB signaling also mediates depolarization-induced suppression of excitation (DSE) by suppressing glutamate release^109^ at CA3-to-CA1 Schaffer collateral synapses. Plateau-triggered eCB signaling could therefore influence both inhibition and excitation. Because rimonabant was administered systemically, its effects on place field formation could include contributions from CB_1_ receptors at these other synapses. Our optogenetic manipulation of CCKBCs complements these pharmacological results, supporting a contribution of CCKBC-mediated DSI to rapid place field formation. The Sncg-Flpo line we used predominantly labels CA1 CCKBCs^78^, supporting a primary contribution of perisomatic inhibition to our findings. CCK-expressing Schaffer collateral-associated (SCA) interneurons instead innervate pyramidal cell dendrites and exhibit weaker DSI than CCKBCs^62,84^. Understanding how plateau potentials recruit eCB signaling across somatic and dendritic compartments will require subcellular-resolution imaging of membrane voltage and eCB dynamics, which will be technically feasible with further development of the genetically encoded voltage and eCB sensors, optogenetic actuators/inhibitors, and high-speed optical systems.

The contribution of eCB-mediated synaptic plasticity to learning extends beyond the hippocampus. Studies across brain regions have also linked eCB-mediated synaptic plasticity to threat memory generalization^64^, learned suppression of innate fear responses^65^, and one-shot learning^66^. Beyond learning, eCB-mediated synaptic plasticity in the nucleus accumbens also facilitates engagement in reward-seeking behavior^110^. These studies combined behavioral and circuit analyses in vivo with ex vivo characterization of eCB-dependent synaptic mechanisms. Our approach extends this work by directly and causally linking activity patterns in specific pre- and postsynaptic cells with hippocampal synaptic plasticity as it manifests in behaving mammals, and provides a potentially generalizable all-optical framework for studying eCB-mediated synaptic plasticity across other circuits and behaviors.

## Acknowledgments

We thank I. Soltesz, E. Nedivi, M. Wilson, S. Flavell, and L. Tan for discussion and advice; A. Cohen for sharing viruses; A. Graybiel for sharing mouse lines; R. Cai and Y. Li for sharing the GRAB_eCB_ sensor; Z. Huang for denoising movies; C. Ramakrishnan for assistance with initial molecular cloning; Y. Ning for help with the animal colony; J. Hartwig, T. Kim, and L. Silzer for behavioral training; and all Fan lab members for discussion and comments.

## Author contributions

L.Z.F. and K.S. designed the experiments. L.Z.F. built the optical system. A.K. built the behavioral system. K.W., K.S., X.C., and S.K. conducted virus injection, cranial window surgeries, behavior, in vivo imaging experiments, all-optical experiments, and collected the data. K.S. and S.K. conducted fiber implantation and histology. K.C. performed cloning and characterization of pAce in primary culture. L.Z.F., K.S., S.K., and X.C. analyzed the data. K.S., E.W., and R.P.M. denoised the movies. R.P.M., C.L., I.F., and L.Z.F. performed the simulations. L.Z.F. and K.S. prepared the figures with contributions from X.C., S.K., and R.P.M. L.Z.F. wrote the manuscript with contributions from K.S., R.P.M., and S.K. I.F. supervised the simulation work. L.Z.F. conceived the study, led the overall design, and supervised all aspects of the work.

## Declaration of generative AI and AI-assisted technologies in the manuscript preparation process

During the preparation of this work, the author(s) used Claude to assist with language refinement. All content produced with this tool was reviewed, edited, and verified by the authors, who take full responsibility for the final text.

## STAR Methods

### KEY RESOURCES TABLE

| REAGENT or RESOURCE | SOURCE | IDENTIFIER |
|---|---|---|
| **Bacterial and Virus Strains** |  |  |
| AAV2/9_hSyn-fDio-somQuasAr6a-EGFP | UNC NeuroTools | N/A |
| AAV2/9_CKII(0.4)-Cre | Addgene | 105558-AAV9 |
| AAV2/9_hSyn-DIO-somQuasAr6a-EGFP-P2A-somCheRiff | Janelia Farm Vector Core | N/A |
| AAV2/9_hSyn-fDio-CheRiff-TS-Kv2.1-P2A-tagBFP | UNC NeuroTools | N/A |
| AAV2/9_hSyn-GRAB-eCB2.0 | BrainVTA | N/A |
| AAV2/9_hSyn-GRAB-eCB2.0mut | BrainVTA | N/A |
| AAV2/8_EF1α-DIO-ChRmine-oScarlet-Kv2.1 | Boston Children's Research Viral Core | N/A |
| AAV2/9_hSyn-DIO-pAce-Kv2.1 | Boston Children's Research Viral Core | N/A |
| **Chemicals, Peptides, and Recombinant Proteins** |  |  |
| Rimonabant (SR141716A) | MedChemExpress | cat# HY-14136 |
| Dimethyl sulfoxide (DMSO) | ThermoFisher | cat# 036480-AP |
| Chicken polyclonal anti-GFP antibody | Antibodies Incorporated (Aves Labs) | cat# GFP-1010; RRID: AB_2307313 |
| Donkey anti-Chicken IgG (H+L) antibody, Alexa Fluor 647 | Jackson ImmunoResearch Laboratories | cat# 703-605-155; RRID: AB_2340379 |
| **Experimental Models: Organisms/Strains** |  |  |
| C57BL/6 wild-type mice | Jackson Lab | Stock #000664 |
| Sncg-Flpo transgenic mice | Jackson Lab | Stock #034424 |
| **Recombinant DNA** |  |  |
| LZF2102_hSyn-fDio-somQuasAr6a-EGFP | This work | Addgene XXX |
| hSyn-DIO-somQuasAr6a-EGFP-P2A-somCheRiff | (Tian et al. 2023)<sup>81</sup> | Addgene 178826 |
| LZF2110_hSyn-fDio-CheRiff-TS-Kv2.1-P2A-tagBFP | This work | Addgene XXX |
| AAV2/8_EF1α-DIO-ChRmine-oScarlet-Kv2.1 | (Kishi et al. 2022)<sup>111</sup> | Addgene 183525 |
| **Software and Algorithms** |  |  |
| Matlab R2015b – 2026a | Mathworks | https://www.mathworks.com/products/matlab.html |
| Python 3 (NumPy, SciPy, Matplotlib) | Python Software Foundation | https://www.python.org |
| Labview | National Instrument | N/A |
| NoRMCorre | (Pnevmatikakis and Giovannucci 2017)<sup>112</sup> | N/A |
| ViRMEn | (Aronov and Tank 2014)<sup>113</sup> | https://pni.princeton.edu/pni-software-tools/virmen |
| Volpy | (Cai et al. 2021)<sup>114</sup> | https://github.com/caichangjia/VolPy |
| SUPPORT | (Eom et al. 2023)<sup>115</sup> | https://github.com/NICALab/SUPPORT |
| GLM | (Tseng et al. 2022)<sup>116</sup> | https://github.com/HarveyLab/GLM_Tensorflow_2 |
| GLM analysis of CCKBC firing | This work | Github: XX |
| Simulation of DSI and BTSP | This work | https://github.com/roshnipm/BTSP/ |
| **Other** |  |  |
| Custom-designed microscope | This work | N/A |
| Virtual Reality Setup | (Harvey et al. 2009)<sup>117</sup> | https://github.com/HarveyLab/mouseVR |

### LEAD CONTACT

Further information and requests for resources and reagents should be directed to and will be fulfilled by the Lead Contact, Linlin Fan.

### MATERIALS AVAILABILITY

Plasmids generated in this study and their sequences are available from Addgene.

#### Data and code availability

- Voltage imaging data is available on the XX archive.
- Other materials used in the analysis are freely available upon request.
- Any additional information required to reanalyze the data reported in this paper is available from the lead contact (LZF) upon request.

### EXPERIMENTAL MODEL AND SUBJECT DETAILS

#### Mice

All animal procedures were in accordance with the National Institutes of Health Guide for the care and use of laboratory animals and were approved by MIT’s Institutional Animal Care and Use Committee.

For *in vivo* experiments, 8-12-week-old wild-type C57BL/6 mice and Sncg-Flpo transgenic mice of both sexes were used. Sncg-Flpo mice (JAX: 034424) were bred as heterozygotes by crossing Flpo^+/-^ mice with BL/6 mice. Experimental mice were housed on reverse 12-hour light/dark cycles, with food *ad libitum* and water (outside of behavior training). During training, mice were water-restricted to reach ∼80–85% of their initial body weight.

### METHOD DETAILS

#### Optical system

We adapted our previously described methods for voltage imaging, optogenetic stimulation, and virtual reality (VR) ^34,72^. The optical system combined a voltage imaging microscope with a two-photon microscope (Bruker, Ultima 2Pplus). Voltage imaging paths were guided into the Bruker microscope body via a folding mirror, along with a short-pass dichroic (Bruker, 800SP, 38mm x 25mm x 2mm) to combine with the two-photon beam.

##### Red laser path for voltage imaging

A red laser (CNI Inc., MLL-FN-639, λ = 639 nm, 800 mW single transverse mode) was attenuated using a half-wave plate and polarizing beam splitter. We expanded the collimated beam to ∼10 mm diameter and projected it onto the surface of a holographic reflection-mode liquid crystal spatial light modulator (SLM, Meadowlark E19X12-500-1200) with a resolution of 1920 x 1200 pixels. Polarization of the beam was set with a zero-order half-wave plate. Zero-order diffraction was blocked by a custom anti-pinhole comprised of two magnetic beads (McMaster, 5862K137) on each side of a glass slide (50 mm), placed in a plane conjugate to the sample image plane. The SLM was re-imaged onto the back-focal plane of the objective via a series of relay optics and the Bruker two-photon microscope. Objective lens was a 16× water immersion objective with numerical aperture 0.80 (Nikon, CFI75 LWD 16X W). A mechanical shutter blocked the red laser beam between data acquisitions and a series of OD filters were placed after the red laser for modulating intensity.

The SLM device was controlled by custom software. A user specified area for the SLM to target by drawing on a wide-field epifluorescence image. To reduce motion artifact, illumination targeted to somas were used in majority experiments where motion artifacts were observed. The SLM phased pattern was calculated using the Gerchberg-Saxton algorithm. Red laser intensity was ∼1–3 mW per cell for *in vivo* imaging.

##### Blue laser path for voltage imaging and optogenetics

A blue laser (Coherent, Obis series, λ = 488 nm, 150 mW) was expanded to a collimated beam of ∼17 mm diameter, then projected onto a digital micromirror device with a resolution of 1024 x 768 pixels (DMD, Vialux, V-7001 VIS). The patterned blue beam was combined with the patterned red beam via a dichroic mirror. The DMD was re-imaged onto the sample at a magnification such that one DMD pixel corresponded to 1.43 μm in the sample plane. The DMD optical system enabled patterned blue light stimulation across a field of view of ∼1096 x ∼1461 μm.

The blue laser intensity for voltage imaging was ∼36.0 mW/mm^2^.

##### Wide-field fluorescence imaging path

The image was relayed from the objective to the camera via a series of three lenses including the tube lens inside the commercial Bruker two-photon microscope. Fluorescence was collected on a scientific CMOS camera (Hamamatsu ORCA-Fusion). The final magnification of the optical system was 8x, corresponding to 0.81 μm in the sample plane per camera pixel. A dichroic mirror (Di03-R405/488/561/635-t3-40×55) separated sample fluorescence from the blue and red excitation beams.

An emission filter (Semrock 708/75 nm bandpass filter, FF01-708/75-25) further separated somQuasAr6a fluorescence from scattered excitation light. For pAce, an emission filter (Semrock 525/50 nm bandpass filter, FF03-525/50-25) separated pAce fluorescence from scattered excitation light. An IR-blocking emission filter (Semrock, BSP01-785R-25) was placed for blocking scattered infrared excitation light. All movies are acquired at 1 kHz or 500 Hz. To image at 1 kHz or 500 Hz, the camera region of interest (ROI) was restricted to typically 200 – 400 rows, centered on the image-sensor midline.

##### Control software

The entire setup was controlled by custom software written in LabView. Interfacing was via a National Instruments DAQ (NI cDAQ-9178). The software contained routines for registration of the DMD, SLM, and 2P microscope coordinates to the camera via affine transformations.

#### Cranial windows, virus injections and fiber implantation

##### CA1 virus injection

Virus injections were made using home-pulled micropipettes (Sutter P1000 pipette puller), mounted in a microinjection pump (World Precision Instruments Nanoliter 2020) controlled by a microsyringe pump controller (World Precision Instruments Micro4). The micropipette was positioned using a stereotaxic instrument (Kopf Instruments).

For experiments on voltage imaging of CCKBCs, virus comprised AAV2/9-hSyn-fDIO-somQuasAr6a-EGFP (final concentration ∼1×10^12^ GC/mL). For experiments on probing CCKBC-to-PYR IPSPs and DSI and BTSP, virus comprised a mixture of AAV2/9-Syn-DIO-somQuasAr6a-EGFP-P2A-somCheRiff (final concentration ∼2.3×10^12^ GC/mL), AAV2/9-CKII(0.4)-Cre (final concentration ∼0.25–1.5×10^9^ GC/mL), and AAV2/9-hSyn-fDio-CheRiff-TS-Kv2.1-P2A-tagBFP (final concentration ∼5–7.5×10^11^ GC/mL). For control conditions, wild-type mice were used and virus comprised a mixture of AAV2/9-Syn-DIO-somQuasAr6a-EGFP-P2A-somCheRiff (final concentration ∼2.3×10^12^ GC/mL), and AAV2/9-CKII(0.4)-Cre (final concentration ∼0.25–1.5×10^9^ GC/mL). For voltage imaging with pAce, virus comprised a mixture of AAV2/9-hSyn-DIO-pAce-Kv2.1 (∼0.5–1×10^12^ GC/mL) and AAV2/9-CKII(0.4)-Cre (∼2–4×10^10^ GC/mL).

For experiments on fiber photometry, virus comprised a mixture of AAV2/9-hSyn-GRAB-eCB2.0 (final concentration ∼2×10^12^ GC/mL), AAV2/8-EF1α-DIO-ChRmine-oScarlet-Kv2.1 (final concentration ∼7.5×10^11^ GC/mL), and AAV2/9-CKII(0.4)-Cre (final concentration ∼4×10^11^ GC/mL). For control conditions, virus comprised a mixture of AAV2/9-hSyn-GRAB-eCB2.0mut (final concentration ∼2×10^12^ GC/mL), AAV2/8-EF1α-DIO-ChRmine-oScarlet-Kv2.1 (final concentration ∼7.5×10^11^ GC/mL), and AAV2/9-CKII(0.4)-Cre (final concentration ∼4×10^11^ GC/mL).

For voltage imaging experiments, we injected viruses in the right hippocampal CA1 (200 – 300 nl, 30 – 40 nL/min, AP: −2.0 mm, ML: 1.5 mm, DV: −1.35 mm, and AP: −2.5 mm, ML: 2.0 mm, DV: −1.45 mm). For fiber photometry experiments, we injected viruses at two depths (AP: −2.0 mm, ML: 1.5 mm, DV: −1.35 and −1.25 mm).

##### Cranial window surgery

We adapted published protocol^34,63,118^ for surgery and imaging in CA1. 8-12-week-old C57BL/6 mice and Sncg-Flpo transgenic mice (male and female) were deeply anesthetized with 3-4% isoflurane and maintained with ∼1-2% isoflurane throughout the surgery. Before surgery, animals were subcutaneously administered buprenorphine sustained release (SR) (0.3-1.0 mg/kg), 1 ml saline, carprofen (5 mg/kg) and dexamethasone (4.8 mg/kg). Throughout the surgery, eyes were kept moist using ophthalmic eye ointment. Body temperature was continuously monitored and maintained at 37 °C with a heating pad. The skull was exposed and thoroughly dried.

Virus was injected and then a 3 mm round craniotomy (centered at AP: −2 mm, ML: 2 mm) was opened with a biopsy punch (Miltex). The dura was then gently removed, and the overlying cortex was aspirated using a blunt aspiration needle under constant irrigation with cold artificial cerebrospinal fluid (ACSF)^63,119^. The center region of the external capsule was removed to expose hippocampal CA1. A cannula window was prepared prior to the surgery and comprised a 1.5 mm long stainless steel tube (3 mm outer diameter, MicroGroup) and a 3 mm round #1 cover glass (Harvard Apparatus) glued together with UV curable adhesive (Norland Products, NOA 81). Once bleeding stopped, the cannula was then lowered onto the CA1 surface until the window touched the tissue. The remaining outer surface of the cannula was sealed to the exposed skull with cyanoacrylate adhesive and dental cement that was dyed black using black ink (C&B metabond, Parkell, No. 242-3200). Finally, a stainless steel head plate was fixed onto the exposed skull. Animals were placed on a warming blanket to recover. Animals were typically active within 20 min and returned to their home cage for recovery. To protect the implant, mice were housed in separate cages. Mice were monitored for the next several days and given additional carprofen and buprenorphine if they showed signs of discomfort or infection. Mice were allowed to recover for ∼7 days before beginning water restriction and VR training.

*Fiber implantation*

For fiber photometry experiments, following viral injections as described above, we implanted 200 µm core diameter, 0.39 numerical aperture, 3 mm optical fibers (Thorlabs, FT200EMT) over CA1 (AP: −2.0 mm, ML: 1.5 mm, DV: −1.1 mm). The optical fiber implant was secured to the skull and stainless headplate, and mice were monitored following surgery until recovery from anesthesia. Histology confirmed that the fibers were over the desired brain region.

#### Histology and confocal imaging

##### Histology

For histological analysis, mice that underwent viral injections, cranial window implantation, or optical fiber implantation were transcardially perfused with ice cold PBS, immediately followed by perfusion of 4% paraformaldehyde (PFA). Brains were fixed overnight at 4 °C in PFA, then transferred to PBS. Coronal sections of either 100 μm (for immunohistochemistry) or 150 μm (for regular histology) prepared using a vibratome (Leica) were collected and slice were stored in PBS. For nuclei staining, slices were incubated for 30 min with 4′,6-diamidino-2-phenylindol (DAPI) at 5 μg/mL, washed in PBST (0.1% Triton-X100) for 2 – 3 times, and then imaged.

##### Immunohistochemistry

Brain was harvested as above and coronal sections of 100 μm were prepared. Before staining, slices were washed in PBS. Sections were blocked in 5% normal donkey serum (Jackson ImmunoResearch) in PBST for 60 min at room temperature followed by incubation with primary antibody: chicken anti-GFP (1:3000; RRID: AB_2307313) overnight at 4 °C. Sections were subsequently washed three times in PBST (10 min each) and then transferred to a secondary antibody solution, donkey anti-chicken 647 (1:750; Jackson ImmunoResearch, RRID: AB_2340379) for 3 h at room temperature. Samples were stained with DAPI, washed three times with PBST for 10 min each, and then imaged. All incubation and washing steps were performed with gentle agitation (100 rpm). Confocal fluorescence imaging was performed on an Olympus FV1200 confocal microscope.

##### VR design

We adapted the VR setup from https://github.com/HarveyLab/mouseVR with a few modifications. ViRMEn^113^ software (Virtual Reality Mouse Engine, https://pni.princeton.edu/pni-software-tools/virmen) was used to design and implement the VR environments via a dedicated PC. Virtual environments were projected from a laser projector (LaserBeamPro C200) onto a parabolic screen that surrounded the mouse. Animals were head-fixed and ran on an 8-inch-diameter styrofoam ball with one axis fixed. The virtual environment was updated following movements of the animal, measured by two optical mouse sensors underneath the ball. Sucrose water rewards were given at the end of the track.

A National Instruments DAQ (NI USB-6003) was used to interface with the VR setup. Using ViRMEn and the NI-DAQ, behavioral data, such as environment position, were used to compute custom gate signals, which were written to a NI-DAQ digital or analog output channel and used to synchronize stimulation with specific epochs in the behavior. For synchronization between behavioral data and voltage-imaging acquisition, the VR NI-DAQ sent TTL pulses to the voltage imaging DAQ at each trial start and end event, and computer timestamps were recorded on the behavior and voltage imaging computers. In the meantime, other real time information about behavior such as solenoid control signals and ball rotational velocities were also copied to the voltage imaging DAQ and computer.

##### Behavioral training

After surgery, mice were allowed to recover for ∼7 days before beginning water restriction and VR training. To motivate mice to run, mice were placed on a water schedule in which they received 1 mL of water per day. Body weights were checked to ensure mice reached ∼80–85% of their pre-water-restriction weight and they were given enough water to maintain this weight. After ∼5 days of water scheduling, behavior training began. In each training session, we head-fixed mice on the training VR apparatus, centered over the middle of the styrofoam ball with the headplate ∼2.54 cm above the ball.

Sucrose water (0.1 g/mL) was delivered through a spout placed in front of the mouse’s mouth. The lick spout consisted of a feeding tube (Fine science tools, 18061-10) connected to a gravity-fed water line with an in-line solenoid valve (The Lee Company, LHDA0533115H). The solenoid valve was controlled using the NI-DAQ. The water delivery system was calibrated to deliver ∼4 – 5 μL of liquid per drop. For lick detection, a wire was soldered to the feeding tube, and the capacitance of the feeding tube was sensed using an RC circuit. The metal headplate holder was grounded to the same capacitive-sensing circuit. The licks were read in as an analog signal through the NI-DAQ.

Mice were trained to run along a 180-cm virtual track. The virtual track was measured as the number of rotations of the ball to move from one end of the track to the other times the circumference of the ball. The virtual environment was designed as in previous studies^117^; the track had short proximal walls with different textures for each third of the track (0–60 cm: black dots, 61–120 cm: vertical white and black stripes, 121–180 cm: yellow horizontal lines). Distal walls were positioned at 60 cm (gray bricks) and 120 cm (green crosses). The floor at the end of the track was green to mark reward zones. The rest of the floor was black throughout the track. The sucrose water rewards were given at the end of the track. Inter-trial interval (ITI) was set pseudorandomly between 1 and 3 sec. To engage the animals more, rewards were omitted on 10-20% of trials. Mice were trained until the number of trials completed per day reach ∼250 – 300 trials for 2 – 3 days. Training typically took ∼7 – 14 days.

##### *In vivo* voltage imaging

Before imaging sessions started, mice were trained for at least two sessions on the experimental VR rig integrated with the optical system. Trained mice were imaged 1-5 months after virus injection and cranial window surgery. A typical imaging session lasted 1 – 2 hours. Recordings targeting hippocampal CA1 pyramidal cells *in vivo* were performed at a depth of 100 – 250 μm and typically targeted 1 – 10 neurons simultaneously. Recordings targeting hippocampal CCKBCs *in vivo* were performed at a depth of 0 – 250 μm and typically targeted 1 – 5 neurons simultaneously. To characterize CCKBC activity without optogenetic stimulation, in each imaging session, multiple FOVs were imaged at 1 kHz or 500 Hz. For each FOV, a 30 sec protocol of continuous imaging was repeated 4 – 10 times.

##### Center/surround optogenetic stimulation

To probe CCKBC-to-PYR synaptic transmission and plasticity, we defined two optogenetic stimulus patterns. “Central masks” covered individually the cell bodies of 1 – 3 neurons at the center of the field of view. We calculated the geometrical centers of these masks individually. The mean of these centers was set as the coordinates to center the surrounding “annulus mask”.

The annulus inner radius was set to be ∼200 μm from the most non-centered central mask. This distance was selected to minimize the impact of scattered light from the annulus mask. The outer radius of the annulus mask was set as the largest value at which the annulus would be contained within the FOV. Typical outer radii were ∼450 μm.

The image sequence was composed of three composite masks: (1) central masks only; (2) central mask and annulus mask together; (3) annulus mask only. These masks were preloaded into the on-board RAM and digital clock pulses triggered the DMD to sequence through the pre-defined set of exposure patterns.

##### Closed-loop optogenetic stimulation

For closed-loop optogenetic stimulation experiments, voltage imaging was performed as above (*in vivo* voltage imaging). Using ViRMEn and the NI-DAQ on the VR set-up, ongoing behavior of the environment position was used to compute custom gate signals, which were written to the NI-DAQ digital output channel to control optogenetic stimulation. A pixel bitmap was preloaded onto and projected from the DMD for targeted optogenetic stimulation. During each session with closed-loop optogenetic stimulation, the animal initially ran 20 – 30 trials over about 5 mins (defining the Pre epoch). After this baseline epoch, 300 ms targeted optogenetic stimulation were delivered upon crossing the 90 cm point of the virtual track (10 trials for figure 5, or 20 trials for figure 6, ∼2 – 4 mins defining the Stim epoch). This was followed by VR trials without stimulation for 10 – 30 mins (∼40 – 200 trials, defining the Post epoch).

Endogenous background from the brain arising from optogenetic-wavelength illumination contributed to a small step-like increase of fluorescence in the GEVI channel.

##### Simultaneous fiber photometry of eCB signals and optogenetic stimulation

At least 14 d after surgery, photometry was performed with a commercial photometry system (RWD) while head-fixed mice ran on a virtual-reality treadmill. A patch cord (0.37 NA, Doric) connected the system to the implanted fiber. A 470-nm LED (∼8 μW at the fiber tip) was used to excite the GRABeCB sensors and a 410-nm LED (∼10 μW) to obtain the isosbestic signal while minimizing the optical-crosstalk with ChRmine; the two LEDs alternated frame by frame at a total of 10 frames/s giving 5 Hz per channel. For optogenetic stimulation, 635-nm light was delivered through the same fiber in 500-ms trains of 40 Hz pulses (5 ms pulse width, ∼3 mW at the fiber tip), separated by 120 s.

##### Pharmacology

Rimonabant (SR141716A, a CB_1_ receptor inverse agonist; MedChemExpress) was dissolved in DMSO and diluted in sterile saline to a working concentration of 0.2 mg/mL. The drug was administered systemically (2 mg/kg i.p.). Imaging experiments were performed 30 min after drug administration. Control sessions were recorded on separate days, on which the same animals received an equal volume (0.2 mL) of saline i.p. 30 min before recording.

### QUANTIFICATION AND STATISTICAL ANALYSIS

Data were analyzed with custom code written in MATLAB and Python. Voltage imaging data were analyzed as previously described^34,72^.

#### Corrections for photobleaching and motion artifacts

Movies were first corrected for motion using the NoRMCorre algorithm^112^. Movies were then corrected for photobleaching by dividing the movie by an exponential fit of the mean fluorescence.

#### SUPPORT

For a subset of movies, we trained a self-supervised convolutional neural network (SUPPORT)^115^ model to denoise the movies. The network predicted the fluorescence intensity of each pixel using information from neighboring pixels within the same frame and from temporally adjacent frames. Incorporating spatial information within each frame enabled the network to capture rapid fluorescence transients associated with action potentials that were difficult to predict from adjacent frames alone.

##### Image segmentation and waveform extraction

We divided the movie into sub-movies comprising single cells and performed activity-based image segmentation separately in each sub-movie. Whereas correlations often arose between subthreshold voltages and out-of-focus background, we assumed that spiking was not correlated with background, and furthermore that the spatial footprint associated with spiking would be the same as for true subthreshold dynamics. For segmentation purposes, we first removed subthreshold signals with a 100 Hz high-pass filter; movies were then segmented semi-automatically using activity-based segmentation algorithms. Principal components analysis was followed by time-domain independent components analysis (PCA/ICA) ^120^. The spatial masks from PCA/ICA were then applied to the original movies without high-pass filtering to extract fluorescence traces.

##### Removing scattering background with center-surround stimulation

Flashes of blue light delivered in an annular pattern induced tissue autofluorescence which bled into the voltage recordings from centrally located neurons. To correct for this crosstalk, background fluorescence from a region surrounding the central imaged cells was subtracted from the fluorescence of the recorded cells.

##### Spike finding and scaling of fluorescence recordings

A simple threshold-and-maximum procedure was applied for spike detection. Fluorescence traces were first high-pass filtered, and initial threshold was set at 4x noise level. This threshold was then manually adjusted. All fluorescence signals were normalized to spike height.

##### Spike removal for calculations of subthreshold waveforms

For spike removal, spikes were digitally removed and replaced with linear interpolation of the surrounding data. Linear interpolations were performed between data-points 2-3 ms before and 3-4 ms after action potential peak. To compute ΔV_m_, fluorescence values were low-passed filtered (session below, *Ramping subthreshold membrane potential*) and compared with mean fluorescence of the entire trace after spike removal (including a segment of the intertrial interval). Average IPSP traces are shown after 5-sample Gaussian filtering. The IPSP amplitude was measured as the minimum height of the PSP measured within 20 ms after the offset of the stimulation pulse.

##### Signal extraction and spike detection using VolPy

For a subset of movies, we used VolPy^114^, implemented in the CaImAn framework (v1.13.2) and called from MATLAB. Movies were first corrected for motion using the NoRMCorre algorithm^112^. VolPy then corrected for photobleaching by high-pass filtering the fluorescence signal at each pixel at 0.33 Hz. VolPy used the DMD- or SLM-defined target masks as the initial region of each cell, and then computed a spatial filter for each cell by ridge regression. Background fluorescence was removed by regressing out the first eight principal components of the fluorescence signals from surrounding pixels. Fluorescence traces were then high-pass filtered at 30 Hz, whitened, and matched to a cell-specific spike template, and spikes were detected at a threshold of 4.5 times the estimated noise standard deviation. The spatial filter and spike times were refined over two iterations. Because VolPy automatically lowered this threshold when fewer than 10 candidate spikes were detected, we visually inspected the results for each cell.

##### Firing rate maps

To create firing rate maps, we divided the virtual linear track into 80 bins (2.25 cm each) and calculated the firing rate as the total number of spikes in a bin divided by the total amount of time spent in that bin. The maps were smoothed using a five-point Gaussian window with standard deviation of one. Periods in which the mouse ran slower than 5 cm/s were removed from the analysis. Cells with VR trials less than 5 were discarded for place cell analysis. Cells with an overall mean firing rate less than 0.1 Hz were discarded for place cell analysis.

##### Place cell identification with spatial information metric

Place cells were identified using a previously published spatial information (SI) metric^82^:

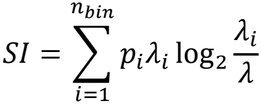

where *i* is the spatial bin, *n_bin_* is the number of bins, *p_i_* is the fractional occupancy of bin *i*, *λ*_i_ is the mean firing rate in position bin *i*, and *λ* is the overall mean firing rate of the cell. To assess the significance of SI, we performed a bootstrap shuffle test. On each shuffling iteration, we circularly permuted the time series of the firing rate relative to the position trace within each trial and recalculated the SI for the shuffled data. Shuffling was performed 1,000 times for each cell, and cells that exceeded over 95% of the permutations were determined to be significant place cells.

##### Place field identification

To identify place fields, we identified groups of adjacent bins with firing rates greater than 0.25 times the rate in the peak bin. We selected only those fields that were longer than 4 bins (9 cm) in length, with a mean in-field firing rate greater than 1.5 Hz and more than 2.5 times the mean out-of-field firing rate.

##### Ramping subthreshold membrane potential

After removing spikes, we low-pass filtered (<3 Hz) the traces using an FIR filter with a 200 ms Hamming window. All fluorescence signals were normalized to spike height. To quantify the ramping subthreshold membrane potential as a function of position along the virtual track, we divided the virtual linear track into 80 bins (2.25 cm each) and then created a map of membrane potential values by grouping the membrane potentials into 80 spatial bins along the track and calculating an average membrane potential for each bin. The membrane potential map was smoothed using a five-point Gaussian window with a standard deviation of one. Periods in which the mouse ran slower than 5 cm/s were removed from the analysis.

##### Theta oscillation

After removing spikes, we band-pass filtered (6–10 Hz) the raw traces using an FIR filter with a 200-ms Hamming window and derived the amplitude vector using the Hilbert transform. All fluorescence signals were normalized to spike height. To quantify the theta-rhythm amplitude as a function of position along the virtual track, we divided the virtual linear track into 80 bins (2.25 cm each) and then created a map of theta-rhythm amplitudes by grouping the amplitude into 80 spatial bins along the track and calculating an average amplitude for each bin. The theta-rhythm amplitude map was smoothed using a five-point Gaussian window with a standard deviation of one. Periods in which the mouse ran slower than 5 cm/s were removed from the analysis.

##### Locomotion

Running speed was measured in the VR setup. A locomotion epoch was defined by the running speed reaching 2.5 cm/s and staying above threshold for at least 1 s. An immobility epoch was defined by the running speed lower than 2.5 cm/s and staying below the threshold for at least 1 s.

##### Generalized linear model

Following Runyan et al.^121^, to estimate how much each behavioral variable contributed to CCKBC firing, we fit a Poisson generalized linear model (log link) to each CCKBC’s spike counts in 100 ms bins. The predictors included running speed, track position, locomotion onset and offset, reward delivery, licking, and inter-trial interval. Running speed was represented by 6 raised-cosine basis functions on a log(1 + speed) scale (0–60 cm/s), and position during laps by 9 Gaussian basis functions evenly spaced along the 180-cm track (half-width at half-maximum (HWHM), 18 cm). Behavioral events were convolved with Gaussian temporal kernels (locomotion onset, offset, and reward, 9 kernels spanning −2 to 2 s, HWHM 0.5 s; licking, 7 kernels spanning −0.5 to 1 s, HWHM 0.25 s). The intertrial interval was represented by the fraction of each bin during which the screen was off. Locomotion onset and offset were defined as transitions between rest (≤2.5 cm/s) and running (>2.5 cm/s), with both bouts lasting ≥1 s and separated by ≤0.5 s.

Predictors were z-scored, and models were fit with a ridge penalty selected by nested cross-validation. Cross-validation held out whole recordings, so every prediction came from a model fit without that recording; cells with fewer than 3 recordings used 5 contiguous blocks per recording instead. Model performance was quantified as the fraction of variance in firing rate (1 s windows) explained on held-out data, relative to the cell’s mean firing rate. The unique contribution of each variable was quantified as the decrease in held-out log-likelihood (bits per spike) when its predictors were removed from the full model; locomotion onset and offset were removed together. Significance was assessed for each cell by circularly shifting the spike train within each recording (≥ 2 s, 500 shuffles) and recomputing the unique contribution. We computed p = (1 + number of shuffled values ≥ observed value)/501. For each variable, the number of significant cells was compared with the 5% expected by chance using a one-sided binomial test, Bonferroni-corrected across six variables. Analyses included 51 cells from 5 mice for which each variable was present in at least two cross-validation folds containing ≥50 spikes each.

##### eCB photometry analysis

Photometry and virtual-reality data were synchronized by TTL pulses. Each channel was divided by its 120-s moving median to correct for photobleaching. The 410-nm signal was smoothed over 3 samples and fitted to the 470-nm signal by least-squares linear regression across each recording (F470 ≈ a·F410 + b), and the fit was subtracted. Samples acquired during 635-nm light delivery (0-0.5 s after stimulation onset) showed a small light-induced increase in fluorescence, also present in eCBmut mice, and were therefore excluded from the fit and left blank. ΔF/F (%) was 100 × (corrected signal − baseline mean) / baseline F470, with baselines of −5 to 0 s before optogenetic stimulation and −5 to −1 s before movement onset.

Locomotion was defined as running speed (5-frame moving average) > 2.5 cm/s for ≥ 1 s; all other periods were immobility. Movement onsets were times at which forward speed (1-s moving average) exceeded 1 cm/s after ≥ 1 s below it; onsets from 10 s before to 30 s after optogenetic stimulation onset were excluded. Optogenetic stimulation responses were analyzed only in trials with no locomotion from 5 s before to 10 s after optogenetic stimulation onset.

Trials were averaged within each mouse, then across mice. Peak responses were quantified as the maximum of each mouse’s trial-averaged trace within 0–3 s after stimulation onset or 0–10 s after movement onset. The apparent decay time constant (τ) of the stimulation-evoked fluorescence transient was estimated by fitting A·exp(−t/τ) from the peak to 10 s after stimulation onset. Values are mean ± SEM across mice. Groups were compared by two-tailed unpaired Student’s t-test on per-mouse peaks; trial-level Wilcoxon rank-sum tests are reported as descriptive only.

#### Statistics

All error ranges represent standard error of the mean, unless otherwise specified. For the same neurons during locomotion and immobility, inside/outside of place field, before/after drug administration, with/without surrounding CCKBC activation, before/after optogenetic stimulation, and before/after plasticity, the paired sample t-test was used. For two-sample comparisons of a single variable, Student’s t-test was used. In cases where the underlying distributions were non-Gaussian, the Kruskal-Wallis test was used. Probabilities of the null hypothesis *p* < 0.05 were judged to be statistically significant.

#### Numerical model of the CA1 circuit

##### Model inputs from CA3

We simulated a mouse running at a constant speed of v = 22 cm/s along a track of length L = 180 cm. Each lap lasted 8.18 s and began at 0 cm. We integrated the equations by the forward Euler method with a 1-ms time step (8,182 steps per lap). To mimic optogenetic stimulation on induction laps, we injected 600 pA into the CA1 pyramidal cell for 300 ms as the mouse ran from 90 to 96.6 cm.

Each CA1 pyramidal cell received inputs from N = 100 CA3 pyramidal cells with Gaussian place fields centered 1.8 cm apart. The normalized firing rate *c_i_*(*x*) of CA3 pyramidal cell *i* peaked at its field center *x_i_*. We defined *d_L_* as the shortest distance from the position of the mouse *x* to the place field center *x_i_* along the circular track.

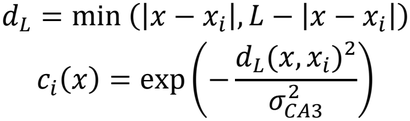

where *σ_CA_*_3_ = 21 cm. We set the initial weight of each CA3 input to *w_i_* = 1. The total excitatory input to the CA1 pyramidal cell was

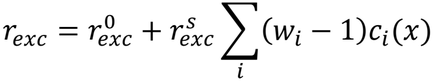

Thus, excitation was initially uniform along the track. Potentiation of a CA3 input increased excitation of the CA1 pyramidal cell within the place field of the presynaptic cell.

##### CA1 membrane potential

We described the CA1 pyramidal cell by a single electrical compartment with a voltage-dependent inward current to simulate the plateau potential:

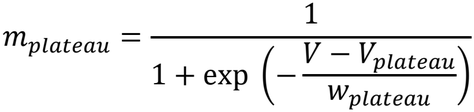

where *I_inj_* is the injected current and *R_in_* is the input resistance. We expressed all conductances in units of the leak conductance 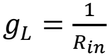, with 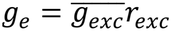 and 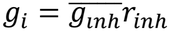. The plateau conductance gate was modeled with a sigmoid function:

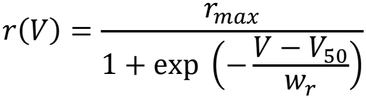

where *V_plateau_*= -38 mV is the half-activation voltage. We used a separate sigmoidal function to calculate the firing rate of the CA1 pyramidal cell from its membrane potential:

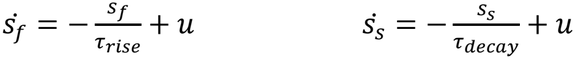

##### BTSP learning rule

We assumed that firing of a CA3 pyramidal cell left an eligibility trace *l_i_* at its synapse onto the CA1 pyramidal cell^31^. A plateau potential in the CA1 pyramidal cell generated an instructive signal *g* common to all synapses. To model the rise and decay of each signal, we passed its input *u* through two low-pass filters:

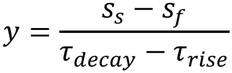

where *s_f_* and *s_s_* represent the fast and slow dynamics, respectively, and *y* represents either the local eligibility trace *l_i_* or the global instructive signal *g*.

We used the rise and decay time constants estimated by Bittner et al.^31^. For the local eligibility trace, the input was the normalized firing rate of the presynaptic CA3 pyramidal cell, *u_l_* = *c_i_*(*x*), with *τ*_rise_ = 212.9 ms and *τ*_decay_ = 1196.4 ms. For the global signal, the input *u_g_* increased linearly with membrane depolarization above a threshold *V_t_*_ℎ_ (a rectified linear function of membrane voltage):

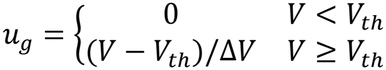

where *V_t_*_ℎ_ = −28.5 *mV* and Δ*V* = 1.6 *mV*, corresponding to a slope of 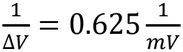. For the global signal, *τ*_rise_ = 101.5 ms and *τ*_decay_ = 454.8 ms. We varied the threshold and slope separately to test the sensitivity of the model to these parameters (Fig. S6).

Following Milstein et al.^97^, we assumed that the change in weight of each synapse depended on the overlap in time between the local eligibility trace and the global instructive signal, *o_i_*(*t*) = *l_i_*(*t*)*g*(*t*). We calculated the contributions of potentiation and depression by integrating over each induction lap:

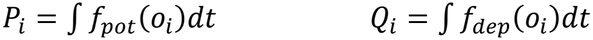

At the end of each induction lap, we updated the normalized synaptic weight *Ŵ_i_* = *w_i_*/*w*_max_ according to:

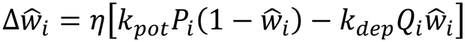

We set the maximum synaptic weight *w*_max_ to 4.68 and the update gain *η* to 0.5. The rate constants *k_pot_* and *k_dep_*, and the sigmoidal functions *f_pot_* and *f_dep_* were based on Milstein et al^97^. For fixed *P_i_* and *Q_i_*, the gain *η* determined how rapidly the synaptic weight approached equilibrium. The normalized equilibrium weight was independent of *η* and was given by the following:

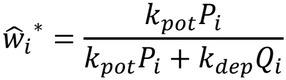

##### DSI

To approximate the time course of DSI, we adapted the two-step model of Carter and Wang^98^. We used a single variable *S* to represent the combined effects of Ca^2+^ entry and eCB release following postsynaptic depolarization. We used *D* to represent the fraction of CCKBC-mediated inhibition remaining. The two variables followed:

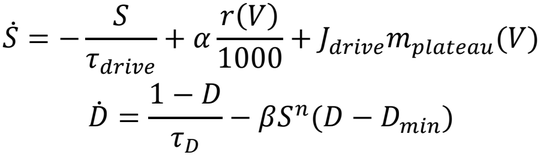

We constrained *S* to be nonnegative, and D to be bounded between [*D_min_*, 1]. In simulations without DSI, *D* = 1.

To calibrate the time course of DSI, we adjusted *τ*_drive_ and *τ_D_* to fit the normalized amplitudes of CCKBC-evoked IPSPs measured after a 500-ms plateau-inducing stimulus (Fig. S6A). We assumed that CCKBCs contributed half of the perisomatic inhibition (*f*_CCK_ = 0.5) and that inhibition from the other interneurons remained constant. The total inhibitory input was thus:

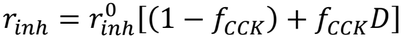

##### Omissions from the model

We modeled the soma and dendrites of the CA1 pyramidal cell as a single compartment. We assumed that the eligibility trace at each synapse depended exclusively on the activity of the presynaptic CA3 pyramidal cell. We did not consider possible effects of disinhibition on local eligibility traces or on the expression of potentiation. We held inhibition from interneurons other than CCKBCs constant.

## DATA AND CODE AVAILABILITY

Data, code, and custom software are available upon request.

## SUPPLEMENTAL FIGURE LEGENDS

**Fig. S1. Subthreshold theta oscillations and behavioral modulation of CCKBC firing during navigation. Related to Figure 1**. (**A**) Mean theta-rhythm amplitude (spikes removed and bandpass filtered 6–10 Hz, Hilbert transformed amplitude) in CCKBCs during locomotion and still (n=73 cells, 5 mice, **p=0.001, two-sided paired-sample *t*-test). (**B**) Mean CCKBC firing rate (black) and running speed (blue) aligned to behavioral events or track position (n=51 cells, 5 mice). Event-aligned firing rates were calculated in 100-ms bins and smoothed with a Gaussian kernel (σ = 200 ms). Orange: reward zone. ITI: inter-trial interval. (**C**) Example 20 s recording of CCKBC spiking and the behavioral variables used to predict firing with a generalized linear model (GLM). (**D**) Basis functions used to model running speed, track position, locomotion onset and offset, reward delivery, and licking. Numbers in parentheses indicate the number of basis functions. (**E**) Cumulative distributions of the fraction of variance in firing rate explained by the GLM in 1-s windows of held-out data. Gray lines indicate individual mice (n=5 mice) and the black line indicates all cells (n=51 cells). (**F**) Unique contribution of each behavioral variable to predicting CCKBC firing (bits/spike). Each circle represents one cell. Filled circles indicate significant contributions (p < 0.05, circular-shift test, Methods). Horizontal lines indicate medians. Fractions of cells with significant contributions were compared with the 5% expected by chance (one-sided binomial test, Bonferroni-corrected across six variables, **p < 0.01, ***p < 0.001, n.s., not significant). (**G**) Four example 30-s recordings from held-out recordings in the top quartile of GLM prediction accuracy. Black and orange-red traces indicate observed and predicted firing rates, respectively.

**Fig. S2. Center-surround optogenetic stimulation does not evoke detectable IPSPs in WT mice lacking somCheRiff expression in CCKBCs. Related to Figure 2**. (**A**) Schematic of the control experiment in wild-type (WT) mice. Sparsely labeled CA1 pyramidal cells co-expressed somQuasAr6a and somCheRiff, whereas CCKBCs lacked somCheRiff expression. (**B**) Schematic of the center-surround optogenetic stimulation patterns. (**C**) Blue: center/surround optogenetic stimulation (repeated at 0.25 Hz). Red: single-trial unfiltered fluorescence waveforms from the central neurons under center/surround optogenetic stimulation. (**D**) Spike raster (n = 13 neurons, 4 mice). (**E**) Mean subthreshold voltage in all optogenetically depolarized central neurons before, during, and after surround stimulation, for probes 1 and 2 (top to bottom). The brief positive transient was consistent with scattered light reaching the central pyramidal cells. (**F**) Surround stimulation evoked no detectable hyperpolarization in central pyramidal cells (PSP amplitude, 1.1%±2.4% of spike height, n = 13 cells, 4 mice, same data as in Fig. 2I). All error bars and shading: SEM.

**Fig. S3. Behavioral controls for optogenetically evoked eCB signaling. Related to Figure 4**. (**A**) Mean fluorescence changes of GRAB_eCB_ (green) and eCBmut (gray) aligned to movement onset (dashed line). (**B**) Fraction of trials with locomotion aligned to optogenetic stimulation onset. Photometry analysis was restricted to trials without locomotion from 5 s before to 10 s after stimulation onset. The red bar indicates optogenetic stimulation (635 nm, 40 Hz, 500 ms). Thus, the ChRmine-evoked increase in GRAB_eCB_ fluorescence occurred in the absence of locomotion. All error bars and shading: SEM.

**Fig. S4. Behavioral controls for CB_1_ receptor blockade. Related to Figures 4 and 6**. (**A**) Running speed as a function of virtual position after saline (red) and rimonabant (2 mg/kg, orange) administration (saline: n = 6 sessions, 5 mice; rimonabant: n = 7 sessions, 5 mice). (**B**) Mean running speed at 90-110 cm did not differ significantly between saline and rimonabant conditions (saline: 23.1 ± 4.3 vs rimonabant: 21.9 ± 3.9 cm/s, p = 0.90). (**C**) Lick rate as a function of virtual position after saline and rimonabant administration. (**D**) Lick rates at the reward location (170-180 cm) did not differ significantly between the two conditions (saline: 3.20 ± 0.45 vs rimonabant: 3.00 ± 0.40 licks/s, p = 0.88). In (**B**) and (**D**), each dot represents one recording session. Bars: mean±SEM across sessions. Statistical comparisons were performed using two-sided paired t-tests on per-mouse means (n = 5 mice). All error bars and shading: SEM. ns, not significant.

**Fig. S5. Spontaneous firing and spatial tuning of CA1 pyramidal cells during CB_1_ receptor blockade. Related to Figure 6**. (**A**) Example fluorescence traces of the same CA1 pyramidal cell recorded after saline (red) and rimonabant administration (2 mg/kg, orange) during navigation before BTSP induction. Black ticks indicate detected spikes. (**B**) Spontaneous firing rates across the virtual track before BTSP induction did not differ significantly between saline and rimonabant conditions (saline: 0.59 ± 0.21 vs rimonabant: 0.79 ± 0.25 Hz, n = 14 cells from 5 mice, p = 0.31). (**C**) Normalized firing rate maps of CA1 place cells recorded after rimonabant administration (2 mg/kg) ordered by virtual space. (**D**) Mean in-field and out-of-field firing rates of the place cells shown in C (in-field: 8.69 ± 0.99 Hz vs out-of-field: 1.19 ± 0.28 Hz, p=7.6×10^−8^). All error bars and shading: SEM.

**Fig. S6. Calibration of the DSI model and sensitivity of plasticity to the instructive signal. Related to Figure 7**. (**A**) Calibration of the DSI model using experimentally measured CCKBC-to-PYR IPSPs (Fig. 3F). Top, simulated current injection (600 pA, 500 ms). Bottom, simulated CCKBC-mediated inhibition (solid line) and total inhibition (dashed line), normalized to their respective baselines. Black triangles indicate experimentally measured IPSP amplitudes normalized to baseline (mean±SEM, n=21 cells, 7 mice). Gray shading indicates the stimulation period. (**B**) Increase in peak synaptic weight after a single induction with and without DSI, as a function of the voltage threshold (top) or slope (bottom) of the rectified linear function driving the global instructive signal. Top, the slope was held fixed at 0.625 mV^−1^. Bottom, the threshold was held fixed at −28.5 mV. (**C**) Potentiation across successive inductions with and without DSI using the parameters in Figure 7. The increase in peak synaptic weight from baseline was normalized to its steady-state increase in each condition.

**Table S1.**
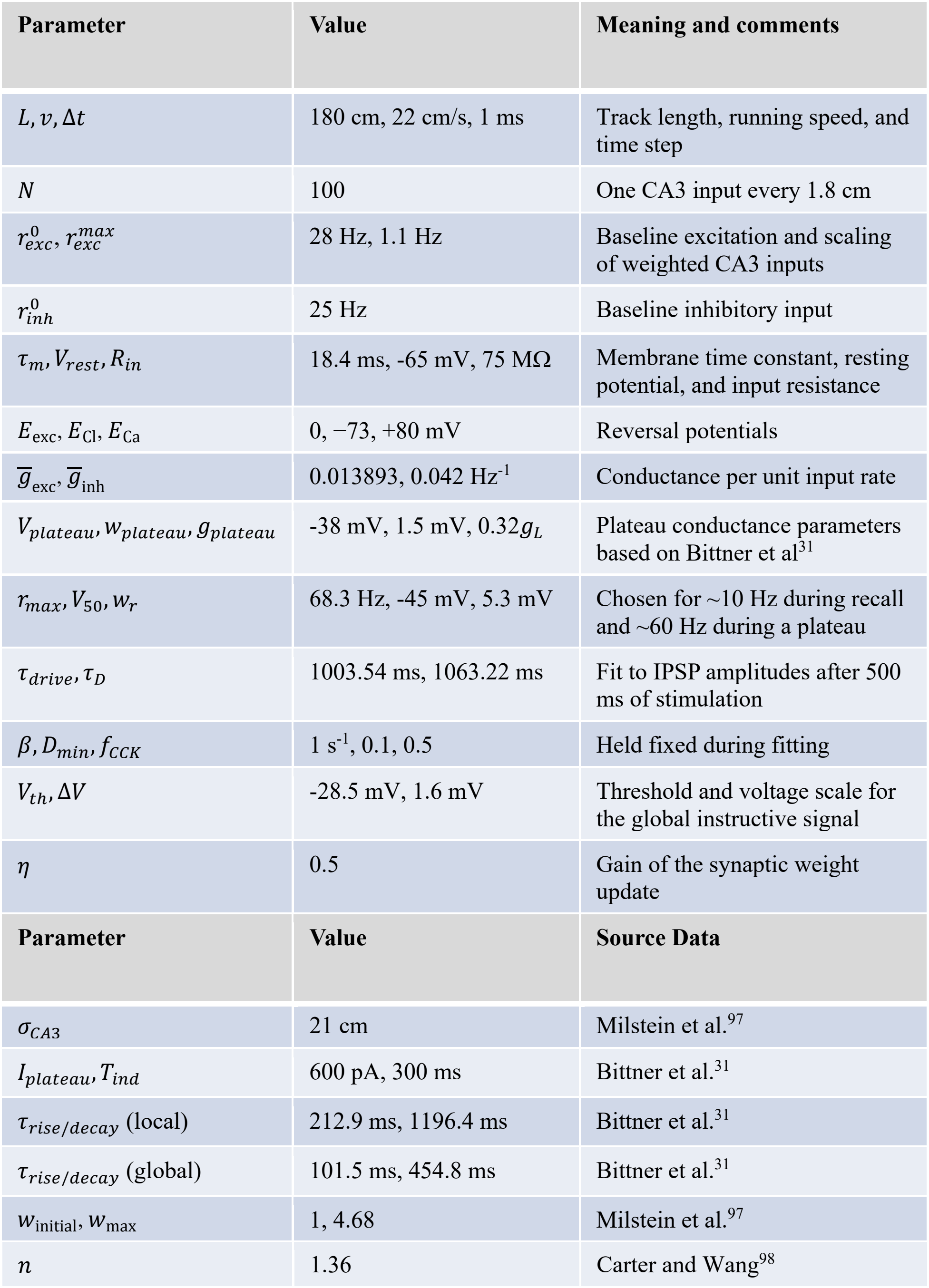
Parameters of the CA1 circuit model. Related to Figure 7. Some parameters were from different brain regions. We verified that where there was uncertainty in parameter values, the simulation results did not qualitatively depend on precise parameter values.

| **Parameter** | **Value** | **Meaning and comments** |
|---|---|---|
| *L*, *v*, Δ*t* | 180 cm, 22 cm/s, 1 ms | Track length, running speed, and time step |
| *N* | 100 | One CA3 input every 1.8 cm |
| *r*<sub>*exc*</sub><sup>0</sup>, *r*<sub>*exc*</sub><sup>*max*</sup> | 28 Hz, 1.1 Hz | Baseline excitation and scaling of weighted CA3 inputs |
| *r*<sub>*inh*</sub><sup>0</sup> | 25 Hz | Baseline inhibitory input |
| *τ*<sub>*m*</sub>, *V*<sub>*rest*</sub>, *R*<sub>*in*</sub> | 18.4 ms, -65 mV, 75 MΩ | Membrane time constant, resting potential, and input resistance |
| *E*<sub>exc</sub>, *E*<sub>Cl</sub>, *E*<sub>Ca</sub> | 0, −73, +80 mV | Reversal potentials |
| *ḡ*<sub>exc</sub>, *ḡ*<sub>inh</sub> | 0.013893, 0.042 Hz<sup>-1</sup> | Conductance per unit input rate |
| *V*<sub>*plateau*</sub>, *w*<sub>*plateau*</sub>, *g*<sub>*plateau*</sub> | -38 mV, 1.5 mV, 0.32*g*<sub>*L*</sub> | Plateau conductance parameters based on Bittner et al<sup>31</sup> |
| *r*<sub>*max*</sub>, *V*<sub>50</sub>, *w*<sub>*r*</sub> | 68.3 Hz, -45 mV, 5.3 mV | Chosen for ~10 Hz during recall and ~60 Hz during a plateau |
| *τ*<sub>*drive*</sub>, *τ*<sub>*D*</sub> | 1003.54 ms, 1063.22 ms | Fit to IPSP amplitudes after 500 ms of stimulation |
| *β*, *D*<sub>*min*</sub>, *f*<sub>*CCK*</sub> | 1 s<sup>-1</sup>, 0.1, 0.5 | Held fixed during fitting |
| *V*<sub>*th*</sub>, Δ*V* | -28.5 mV, 1.6 mV | Threshold and voltage scale for the global instructive signal |
| *η* | 0.5 | Gain of the synaptic weight update |
| **Parameter** | **Value** | **Source Data** |
| *σ*<sub>*CA3*</sub> | 21 cm | Milstein et al.<sup>97</sup> |
| *I*<sub>*plateau*</sub>, *T*<sub>*ind*</sub> | 600 pA, 300 ms | Bittner et al.<sup>31</sup> |
| *τ*<sub>*rise/decay*</sub> (local) | 212.9 ms, 1196.4 ms | Bittner et al.<sup>31</sup> |
| *τ*<sub>*rise/decay*</sub> (global) | 101.5 ms, 454.8 ms | Bittner et al.<sup>31</sup> |
| *w*<sub>initial</sub>, *w*<sub>max</sub> | 1, 4.68 | Milstein et al.<sup>97</sup> |
| *n* | 1.36 | Carter and Wang<sup>98</sup> |

