## Supplementary figures and images for "All-optical physiology identifies inhibitory synaptic plasticity that gates rapid place field formation"

### supplemental figures

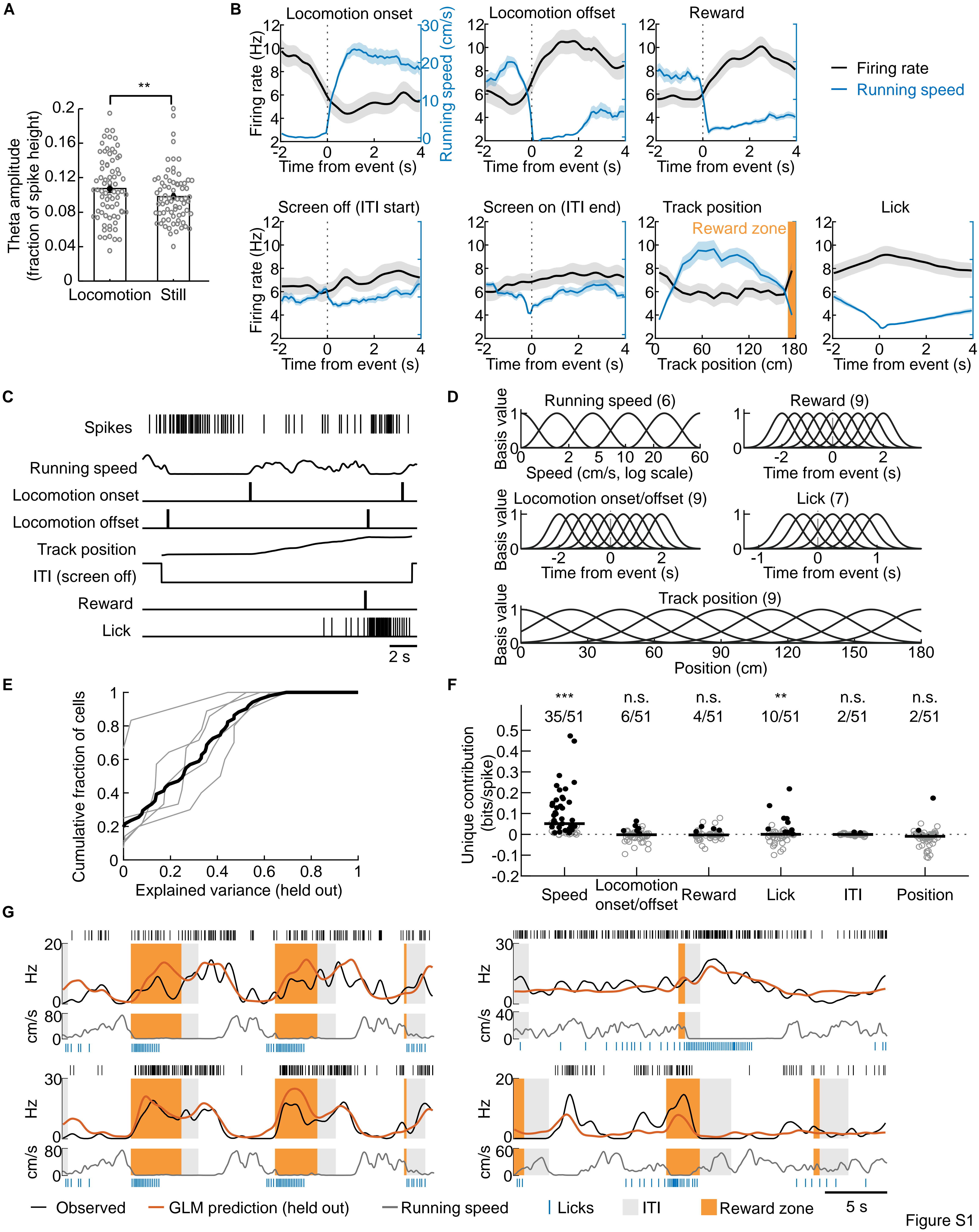

A
**
Theta amplitude (fraction of spike height)
0.2
0.16
0.12
0.08
0.04
0
Locomotion
Still
B
Locomotion onset
Firing rate (Hz)
Running speed (cm/s)
12
10
8
6
4
2
30
20
10
0
-2 0 2 4
Time from event (s)
Locomotion offset
12
10
8
6
4
2
-2 0 2 4
Time from event (s)
Reward
12
10
8
6
4
2
-2 0 2 4
Time from event (s)
Firing rate
Running speed
Screen off (ITI start)
Firing rate (Hz)
12
10
8
6
4
2
-2 0 2 4
Time from event (s)
Screen on (ITI end)
12
10
8
6
4
2
-2 0 2 4
Time from event (s)
Track position
Reward zone
12
10
8
6
4
2
0 60 120 180
Track position (cm)
Lick
12
10
8
6
4
2
-2 0 2 4
Time from event (s)
C
Spikes
Running speed
Locomotion onset
Locomotion offset
Track position
ITI (screen off)
Reward
Lick
2 s
D
Running speed (6)
Basis value
1
0
0 2 5 10 20 60
Speed (cm/s, log scale)
Reward (9)
1
0
-2 0 2
Time from event (s)
Locomotion onset/offset (9)
Basis value
1
0
-2 0 2
Time from event (s)
Lick (7)
1
0
-1 0 1
Time from event (s)
Track position (9)
Basis value
1
0
0 30 60 90 120 150 180
Position (cm)
E
Cumulative fraction of cells
1
0.8
0.6
0.4
0.2
0
0 0.2 0.4 0.6 0.8 1
Explained variance (held out)
F
Unique contribution (bits/spike)
0.5
0.4
0.3
0.2
0.1
0
-0.1
-0.2
*** 35/51 Speed
n.s. 6/51 Locomotion onset/offset
n.s. 4/51 Reward
** 10/51 Lick
n.s. 2/51 ITI
n.s. 2/51 Position
G
Hz
20
0
cm/s
80
0
Hz
30
0
cm/s
40
0
Hz
30
0
cm/s
80
0
Hz
20
0
cm/s
60
0
Observed
GLM prediction (held out)
Running speed
Licks
ITI
Reward zone
5 s


Figure S1

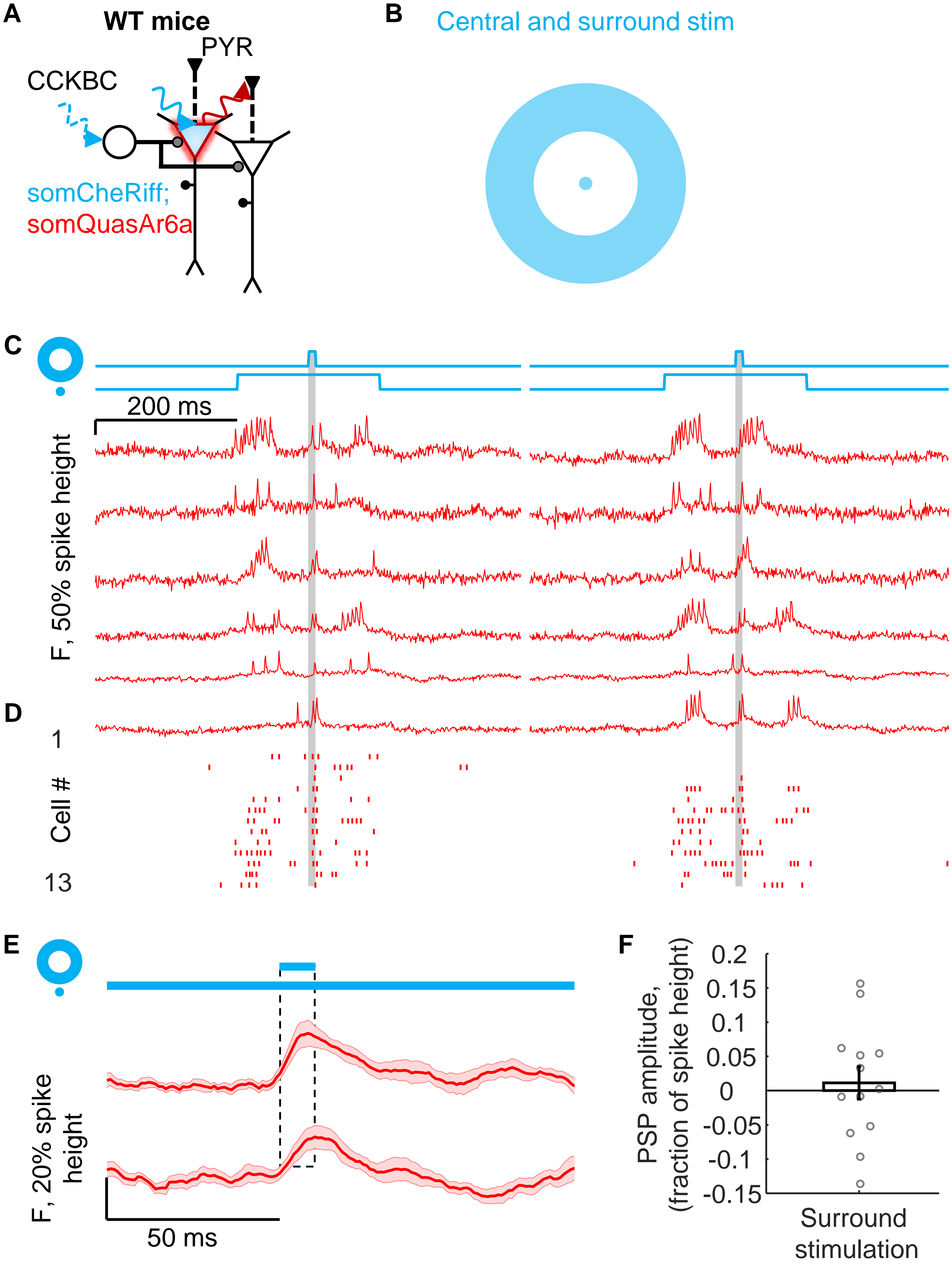

A
WT mice
PYR
CCKBC
somCheRiff;
somQuasAr6a
B
Central and surround stim
C
200 ms
F, 50% spike height
D
1
Cell #
13
E
F, 20% spike height
50 ms
F
PSP amplitude, (fraction of spike height)
0.2
0.15
0.1
0.05
0
-0.05
-0.1
-0.15
Surround stimulation


Figure S2

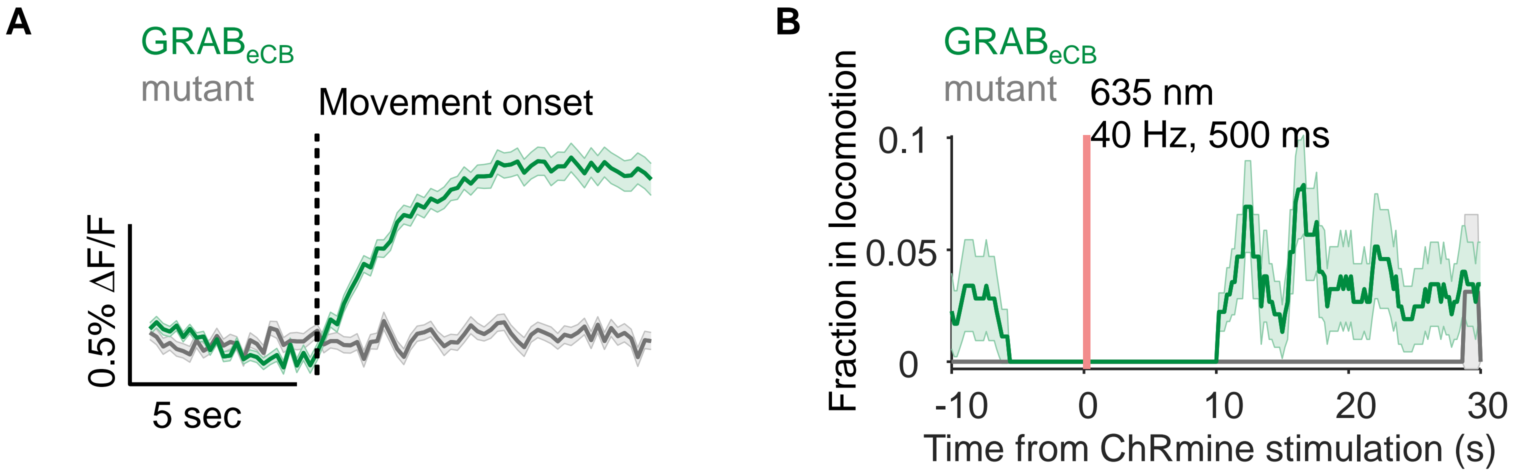

A
$GRAB_{eCB}$
mutant
Movement onset
0.5% ΔF/F
5 sec
B
$GRAB_{eCB}$
mutant
635 nm
40 Hz, 500 ms
Fraction in locomotion
0.1
0.05
0
-10
0
10
20
30
Time from ChRmine stimulation (s)


Figure S3

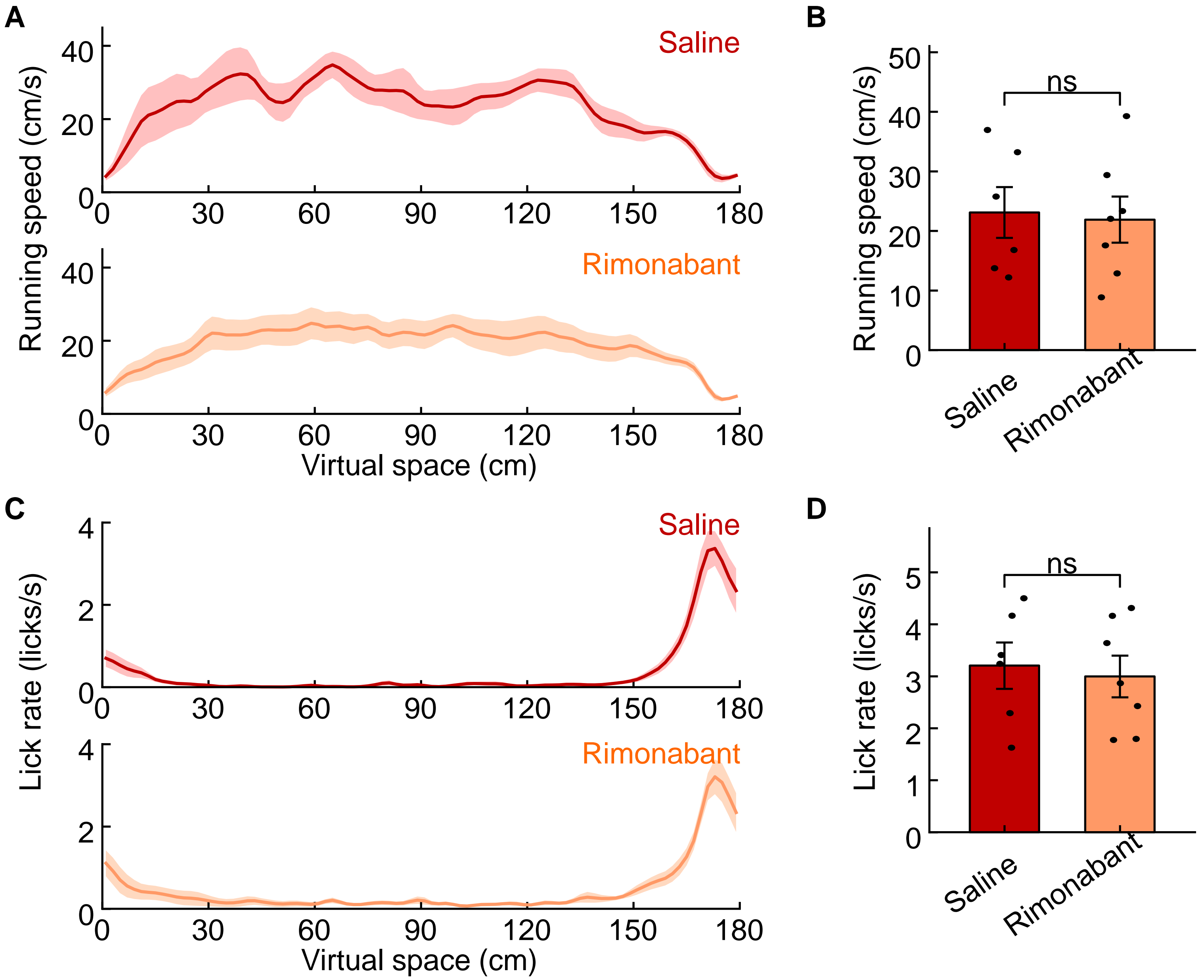

A
Running speed (cm/s)
Saline
40
20
0
0 30 60 90 120 150 180
Rimonabant
40
20
0
0 30 60 90 120 150 180
Virtual space (cm)
B
Running speed (cm/s)
ns
50
40
30
20
10
0
Saline
Rimonabant
C
Lick rate (licks/s)
Saline
4
2
0
0 30 60 90 120 150 180
Rimonabant
4
2
0
0 30 60 90 120 150 180
Virtual space (cm)
D
Lick rate (licks/s)
ns
5
4
3
2
1
0
Saline
Rimonabant


Figure S4

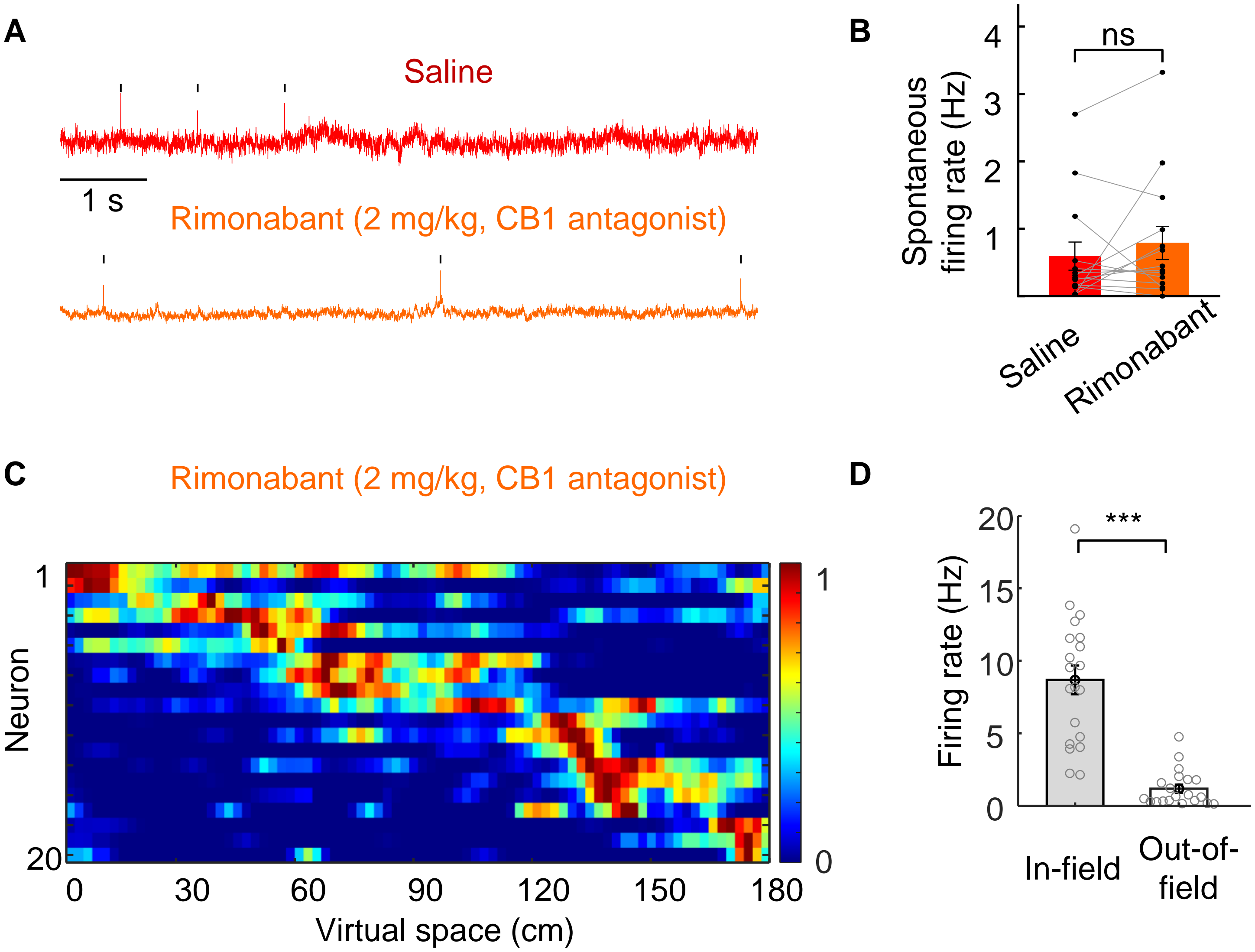

A
Saline
1 s
Rimonabant (2 mg/kg, CB1 antagonist)
B
Spontaneous firing rate (Hz)
4
3
2
1
ns
Saline
Rimonabant
C
Rimonabant (2 mg/kg, CB1 antagonist)
Neuron
1
20
0 30 60 90 120 150 180
Virtual space (cm)
1
0
D
Firing rate (Hz)
20
15
10
5
0
***
In-field
Out-of-field


Figure S5

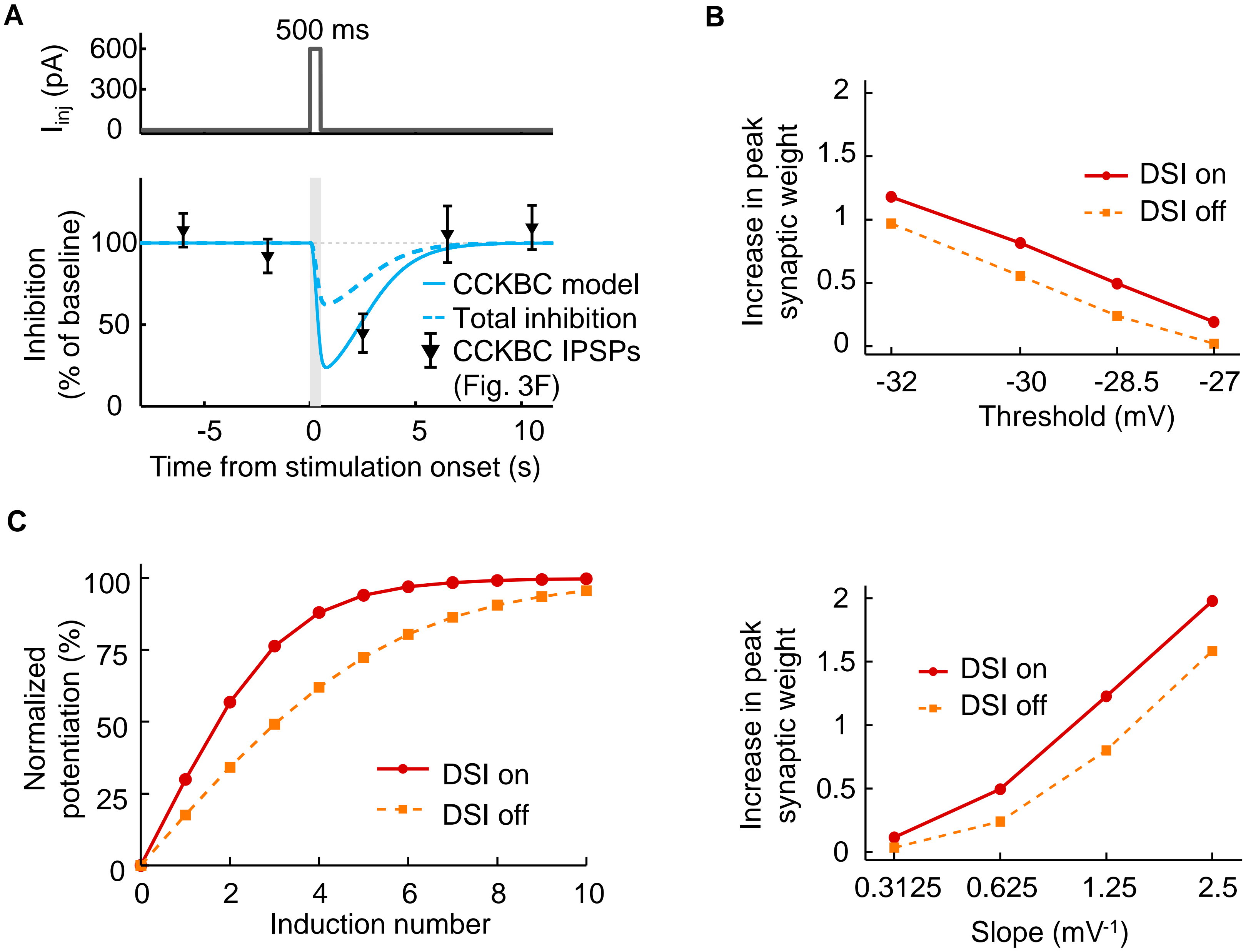


A
500 ms
$I_{inj}$ (pA)
600
300
0
Inhibition (% of baseline)
100
50
0
CCKBC model
Total inhibition
CCKBC IPSPs (Fig. 3F)
-5 0 5 10
Time from stimulation onset (s)
B
Increase in peak synaptic weight
2
1.5
1
0.5
0
DSI on
DSI off
-32 -30 -28.5 -27
Threshold (mV)
Increase in peak synaptic weight
2
1.5
1
0.5
0
DSI on
DSI off
0.3125 0.625 1.25 2.5
Slope ($mV^{-1}$)
C
Normalized potentiation (%)
100
75
50
25
0
DSI on
DSI off
0 2 4 6 8 10
Induction number


Figure S6
